# Tissue Niches Adapt Throughout PDAC Carcinogenesis and Undergo Systemic Remodeling following Genetic KRAS Inactivation and Pharmacologic RAS inhibition

**DOI:** 10.64898/2026.12.13.773601

**Authors:** Emily L Lasse Opsahl, Carlos E Espinoza, Jude Ogechukwu Okoye, Thejaswini Giridharan, Rashmi J Kumar, Jiayue Wang, Emma Shugars, Yaqing Zhang, Timothy L Frankel, Elana J Fertig, Marina Pasca di Magliano

## Abstract

Oncogenic KRAS drives pancreatic cancer progression by regulating both tumor-intrinsic signaling and the surrounding tumor microenvironment. Although pharmacologic RAS inhibitors have shown therapeutic promise, whether they recapitulate the established microenvironmental effects of genetic KRAS inactivation remains unclear. Here, we generated a single cell RNA sequencing atlas of 303,045 cells from 32 mice spanning all stages of pancreatic carcinogenesis, from healthy pancreas through premalignant pancreatic intraepithelial neoplasia (PanIN), pancreatic cancer, and metastasis, with genetic and pharmacologic RAS pathway perturbations. We identified distinct fibroblast and macrophage transcriptional programs associated with disease progression and examined their responses to epithelial-specific KRAS inactivation or systemic RAS inhibition. Both interventions increased the abundance of interferon-activated *Ccr2*^+^ macrophages but induced divergent fibroblast responses. Genetic KRAS inactivation promoted quiescent fibroblast programs, whereas pharmacologic RAS inhibition largely preserved PanIN-associated fibroblast states while expanding a biosynthesis program characterized by increased ribosome biogenesis and translation. Projection of pancreas-derived transcriptional programs onto matched distant tissues revealed this biosynthesis program was similarly enriched in lung fibroblasts following RAS inhibition, suggesting systemic stromal remodeling. Finally, analysis of metastatic lungs treated with the RAS inhibitor followed by withdrawal of treatment revealed increased tumor cell growth-associated transcriptional programs, including MYC and E2F targets, despite no evidence of restored KRAS activity, alongside expansion of inflammatory and myofibroblast programs. Together, these findings indicate that whereas pharmacologic RAS inhibition preserves PanIN-associated fibroblast states and promotes systemic stromal remodeling, genetic KRAS inactivation induces a fibroblast quiescence program. These results suggest that systemic microenvironmental responses to RAS-targeted therapies may contribute to tumor adaptation following therapeutic withdrawal, with potential implications for resistance. This study also provides a resource for investigating microenvironmental signaling following RAS perturbations throughout PDAC carcinogenesis.

## Introduction

Pancreatic ductal adenocarcinoma (PDAC) is currently the third leading cause of cancer-related deaths with a 5-year survival rate of only 13% (**1**). Because PDAC is typically detected at an advanced stage, only about 15-20% of patients are eligible for surgical resection; these patients still have an incredibly high chance of relapse (**2**). Up to 95% of PDAC patients have an activating KRAS mutation, and murine studies have shown that oncogenic KRAS also drives the formation of PDAC precursor lesions, called pancreatic intraepithelial neoplasia (PanIN). PanIN formation is accompanied by fibrosis and immune infiltration, creating a nascent tumor microenvironment (TME) that is maintained throughout disease progression (**3–6**). Notably, recent analyses of human donor pancreata revealed that PanIN lesions are present in approximately 70% of adults, most harboring a KRAS mutation (**7**,**8**). However, only a small fraction of PanIN lesions ultimately progress to cancer. This discrepancy suggests that epithelial KRAS activation alone is insufficient for progression to PDAC and highlights a potential role for the surrounding microenvironment in determining disease trajectory. Understanding how stromal and immune cells respond to therapeutic intervention during early neoplasia may therefore provide insight into mechanisms that promote lesion regression, tissue recovery, and disease progression.

Prior work with an inducible and reversible KRAS^G12D^-driven mouse model showed that long-term genetic inactivation of KRAS results in lesion regression, both at the PDAC and PanIN stages. However, the normal pancreatic microenvironment is only partially restored, suggesting KRAS-induced stromal and immune alterations may persist even after oncogenic signaling is withdrawn (**4**,**5**). More recently, pharmacologic RAS inhibition (RASi) was shown to similarly induce regression of established PanIN lesions, delay tumor onset, and prolong survival when administered during premalignant disease (**9**,**10**). Although KRAS was long considered an undruggable target, RAS-targeted therapies are now entering the clinic and the RAS(ON) multi-selective inhibitor daraxonrasib is showing therapeutic promise for patients with pancreatic cancer. Nonetheless, in previously-treated patients with metastatic disease, only about 30% showed an objective response (**11**), indicating factors beyond tumor-cell intrinsic KRAS signaling, including the TME, may influence therapeutic outcomes.

The mechanism of action whereby mutant KRAS is inhibited fundamentally differs between pharmacologic RAS inhibition and genetic KRAS inactivation. Where genetic models directly inactivate oncogenic KRAS, daraxonrasib targets all forms of GTP-bound RAS, including wild-type. In addition, KRAS inactivation is restricted to the pancreatic epithelium, whereas daraxonrasib is a systemically administered inhibitor that can directly act on stromal and immune cells as well as the epithelium (**12**,**13**). Whether pharmacologic RASi and genetic KRAS inactivation remodel the TME in the same way, and how a systemically acting inhibitor affects tumor-host interactions, remains unknown.

To address these questions, we generated a single cell RNA sequencing (scRNA-seq) atlas of 303,045 cells from 32 mice spanning healthy pancreas and KRAS^G12D^-driven PanIN and PDAC, together with two one-week interventions at the PanIN stage: genetic KRAS^G12D^ inactivation (KRAS-OFF), which acts only in activated epithelium, and the RAS(ON) multi-selective inhibitor RMC-7977 (RASi), which acts in all cells. Leveraging these data, we sought to first understand the progression of the cellular phenotypes in the pancreatic microenvironment over time. Our analysis defines gene signatures that distinguish fibroblast and macrophage phenotypes that vary across disease stage differently for each perturbation. Our findings indicate that pharmacologic RAS inhibition does not phenocopy genetic loss of oncogenic KRAS in the pancreatic microenvironment. Instead, RASi induces distinct stromal and immune cell states, revealing previously unappreciated consequences of systemic RAS inhibition. Defining these responses provides key insight into how the microenvironment responds to RAS withdrawal and may inform strategies to enhance therapeutic responses and prevent disease recurrence.

## Methods

### Mice

Mice were housed in the specific pathogen-free animal facility in the Rogel Cancer Center at the University of Michigan and overseen by the University of Michigan Unit for Laboratory Animal Medicine. Male and female age-matched mice were utilized for experiments, and littermates were used whenever possible. Mouse studies were approved by the Institutional Animal Care and Use Committee at the University of Michigan (protocol #PRO00011612).

iKRAS (*Ptf1a-Cre; Tet-O-Kras^G12D^; Rosa26^rtTa/rtTA^*) mice were generated as previously described (**3**,**4**). To activate oncogenic KRAS, mice (6–14 weeks of age) were given doxycycline chow (1 gm/kg, Bio-Serv, #F3949) *ad libitum* for up to 17 weeks. Mice in the OFF experimental group were taken off doxycycline for 1 week. Mice in the RASi experimental group remained on doxycycline and were orally gavaged with RMC-7977 (SelleckChem, #E1858, 10 mg/kg) or vehicle (10% DMSO, 90% corn oil) for 7 days.

iKRAS;p53 (*Ptf1a-Cre; Tet-O-Kras^G12D^; Rosa26^rtTa/rtTA^; Trp53^R172H/+^*) mice were generated as previously described (**4**,**5**). Mice (6–12 weeks) were given doxycycline chow (1 gm/kg, Bio-Serv, #F3949) *ad libitum* for at least 20 weeks until a palpable pancreatic tumor formed. Pancreata, lungs, and liver were then collected.

KC (*Ptf1a-Cre; Kras^G12D^*) mice were generated by crossing *Ptf1a-Cre* mice with *LSL-Kras^G12D^* mice. Mice were aged until primary tumors were palpable. Mice were gifted to us by Dr. Kyoung Lee (University of Michigan).

KPC (*Ptf1a-Cre; Kras^G12D^; Trp53^R172H/+^*) mice were generated by interbreeding *Ptf1a-Cre* mice, *LSL-Kras^G12D^* mice and *Trp53^R172H/+^* mice. Mice were aged until primary tumors were palpable. Mice were gifted to us by Dr. Kyoung Lee.

### Orthotopic surgery

6694c2-met cells (*Ptf1a-Cre; Kras^G12D^; Trp53^R172H/+^*; C57BL/6J background) were generated by Dr. Stephanie Dougan’s laboratory as described (**14**). Wild-type black 6 mice were orthotopically implanted with 10,000 cells (200 cells/µL) suspended in a 1:1 mixture of RPMI 1640 (Gibco, 11875119) supplemented with 1% Glutamax (Gibco, #35050061), 1% minimum essential medium NEAA (Gibco, 11140050), 1% sodium pyruvate (Gibco, 11360070), 10% FBS, and 1% penicillin–streptomycin and Matrigel matrix basement membrane. One week post-surgery, mice started oral gavage of RMC-7977 (SelleckChem, #E1858, 10 mg/kg) or vehicle (10% DMSO, 90% corn oil). Mice followed a treatment scheme of 5 days on followed by 2 days off treatment. Vehicle-treated mice reached humane endpoint at 3 weeks post-surgery. The remaining mice were split into two groups: (1) remained on RMC-7977 for another week (“RASi”) and (2) removed from RMC-7977 and put on vehicle for 1 week (“RASi Withdrawal”). All remaining mice were harvested 4 weeks post-surgery.

### Histology

Following pancreas removal, mouse lung and liver tissues were perfused through the trachea and heart with 30 mL of 10% neutral-buffered formalin. Tissue that was used for single-cell RNA sequencing was instead perfused with 30 mL of PBS for live cell isolation. Tissue was then divided for single cell isolation or histology. Tissues used for histology were incubated in 10% neutral-buffered formalin for 24 hours and embedded in paraffin for sectioning followed by hemoxylin and eosin staining.

### Immunofluorescence

For immunofluorescence (IF) stains, slides were deparaffinized through serial incubation: xylene (twice, 5 minutes), 100% ethanol (twice, 5 minutes), and 95% ethanol (twice, 1 minute). Slides were subjected to antigen retrieval by microwaving in Antigen Retrieval Citra (BioGenex, HK0860823). All stains were performed using the Tyramide SuperBoost Kit (Invitrogen, B40922): slides were quenched with 3% hydrogen peroxide, blocked with 10% goat serum, and incubated overnight with primary antibody. The next day, slides were incubated with poly-horseradish peroxidase–conjugated secondary antibody for 1 hour and then with tyramide signal amplification solution for 10 minutes. Slides were subject to antigen retrieval by microwaving in Antigen Retrieval Citra, blocked with 1% BSA, and then incubated with primary antibody overnight. On day 3, slides were incubated with secondary antibody for 45 minutes. DAPI was added in the last 5 minutes of incubation. Slides were mounted with ProLong Diamond (Thermo Fisher Scientific, P36930).

### Imaging and quantification

#### Brightfield Imaging

Brightfield images were captured using an Olympus BX53 Upright Microscope, an Olympus DP80 digital camera, and Olympus cellSens Software.

#### Immunofluorescence Imaging

IF images were slide scanned using the Vectra Polaris Automated Quantitative Pathology Imaging System. All IF images were quantified using QuPath version 0.6.0 (**15**). Nuclei were identified using the DAPI channel with QuPath’s clel detection algorithm with a requested pixel size of 0.5 µm. The following cell detection parameters were set: radius of 8 µm, sigma of 1.5 µm, minimum area of 10 µm^2^, maximum area of 400 µm^2^, and an intensity threshold of 25. Cell boundaries were estimated by expanding detected nuclei by 5 µm. For the purpose of cell classification, morphologic measurements and fluorescence intensity features were computed for nuclear, cytoplasmic, and whole-cell compartments.

#### H&E Image Quantification

H&E-stained slides were scanned and imported into QuPath (v.0.5.1) for analysis. Scanned images were separated into three categories (high, mid and low) based on visual inspection of total acinar content in each slide. Total pancreatic tissue was manually annotated and its area measured. Normal acinar, stroma and duct-like tissues were identified using pixel classifiers set at distinct thresholds. Thresholds were hierarchical, the first of which classified stroma- and collagen-rich versus non-stromal areas. A second thresholder limited to the non-stromal regions included limitations to area and defined acinar-rich regions. Acinar-poor regions were designated as duct-like. Applied pixel thresholders were distinct based on the category as defined by visual inspection to avoid inconsistencies in tumor versus healthy pancreas recognition. Area for each region defined by thresholders was calculated and exported. All analysis was done blinded to treatment.

#### Immunofluorescence Image Quantification

To classify epithelial cell phenotypes, object classifiers were trained within QuPath using manually annotated cells representative of positive and negative staining patterns for E-cadherin (ECAD), cytokeratin-19 (CK19), and amylase. Machine-learning classifiers were generated using QuPath’s OpenCV-based artificial neural network (ANN) classifier and incorporated cellular features. Following training, classifiers were applied to all detected cells across whole slide scanned images to assign ECAD, CK19, and amylase positivity. Cells classified as ECAD-positive were further categorized into epithelial cell states based on amylase- and CK19-positivity. Cell-state proportions were calculated for each pancreas as a fraction of ECAD^+^ cells. ECAD^+^ cells that lacked detectable expression of both amylase and CK19 were excluded from compositional calculations and analyses. Compositional differences in epithelial cell-state distributions among experimental groups were assessed in R version 4.5.2 using Dirichlet regression (DirichletReg version 0.7-2) (**16**). To identify cell populations contributing to compositional changes, proportions of amylase^+^, amylase^+^CK19^+^, and CK19^+^ cells were analyzed separately using linear models with experimental groups as the predictor variable. Pairwise group comparisons were performed using estimated marginal means (emmeans version 2.0.3) (**17**) with Tukey adjustment for multiple testing.

Analysis of phospho-ERK (pERK) and Ki67 stains were done using the same cell detection workflow described above. Stain-positive proportions were calculated for each pancreas as a fraction of ECAD^+^ cells. Statistical analyses were performed using the rstatix package (version 1.0.0) (**18**). Differences among experimental groups were assess using a Kruskal-Wallis test followed by Dunn’s multiple comparisons test with Benjamini-Hochberg correction for multiple testing.

#### Visualization of Imaging Quantification

Data visualization was performed in R version 4.5.2 using the ggplot2 package (version 4.0.3) (**19**). Data are represented as mean ± SEM; adjusted p-values < 0.05 were considered statistically significant. Each data point represents a single whole pancreas section from an individual mouse. Statistical annotations were added using the ggpubr package (version 1.0.0) (**20**).

### Generation of scRNA-seq datasets

Pancreatic, liver, and lung tissues were harvested immediately following euthanasia. Prior to collection, livers and lungs were perfused with PBS. All tissues were mechanically minced and incubated with either collagenase V (pancreas and liver; Sigma-Aldrich, C9263) or collagenase P (lung; Sigma-Aldrich, #11249002001) for up to 30 minutes at 37°C under constant shaking. Cell suspensions were sequentially filtered through 500-, 100-, and 40-µm mesh strainers. Red blood cells were removed by incubation with ACK lysis buffer (Gibco, A1049201). For liver samples only, residual debris was further removed using Debris Removal Solution (Miltenyi Biotec, #130-109-398) according to manufacturer’s instructions. We enriched for viable cells using the MACS Dead Cell Removal Kit (Miltenyi Biotec, #130-090-101).

Single-cell samples were submitted to the University of Michigan School of Medicine Advanced Genomics Core Facility for library preparation and sequencing. Samples were run using 50-cycle paired-end reads on the Illumina NovaSeq 6000 Sequencing System to a depth of 100,000 reads per cell and expected cell count of 10,000. Raw data were aligned to the GRCm39-2024 reference mouse genome using Cell Ranger (version 8.0.0-10.0.0) with default settings.

### scRNA-seq analysis

scRNA-seq datasets were analyzed using R Project for Statistical Computing version 4.5.2, with RStudio version 2026.06.0+242 and Seurat version 5.5.1 (**21**,**22**). Ambient RNA was estimated and removed for each sample independently using CellBender remove-background version 0.3.0 (**23**). Cells were excluded if they met the following criteria: counts <800 or >100,000 and >15% mitochondrial RNA composition. Variable genes were determined using the FindVariableFeatures function, and resulting genes were used to center and scale data using the ScaleData function. Principal component analysis (PCA) was performed using RunPCA, and all datasets were batch-corrected with the IntegrateLayers function using the reciprocal PCA integration method. Cells were clustered with the FindNeighbors and FindClusters functions; we used dimensions accounting for approximately 90% of PCA variance. Uniform Manifold Approximation and Projection (UMAP) clustering was done using the RunUMAP function. Clusters were manually annotated using a list of defined cell type markers.

Epithelial KRAS activity was quantified using the MSigDB Hallmark gene sets HALLMARK_KRAS_SIGNALING_UP, which contains genes upregulated with oncogenic KRAS, and HALLMARK_KRAS_SIGNALING_DN, which contains genes downregulated with oncogenic KRAS (msigdbr version 26.1.0) (**24**,**25**). Gene signatures were restricted to genes detected in the epithelial dataset. Seurat’s AddModuleScore was used to calculate a module score for each gene signature. KRAS activity was defined as the KRAS UP score minus the KRAS DN score. Feature plots of KRAS activity were made with scCustomize (v 3.3.0) (**26**). Cells with a positive score were colored; cells with KRAS activity ≤ 0 are shown in gray. For the purpose of downstream cell-cell signaling, epithelial cells with KRAS activity scores above the 90^th^ percentile of all epithelial cells were classified as KRAS-high; remaining epithelial cells were classified as other epithelial cells.

### dominoSignal cell-cell interactions

#### Transcription factor activity inference

Transcription factor (TF) activity was inferred for each cell with decoupleR (v 2.16.0) (**27**). The mouse CollecTRI regulon network (**28**) was expanded with TF-target interactions from the human CollecTRI network that were not present in the mouse network. TF-target pairs with conflicting modes of regulation were removed. TF activity was then scored for each cell with the AUCell method (**29**) (decoupleR::run_aucell) using log-normalized expression across all cells in the pancreas dataset.

#### Cell-cell signaling: all pancreatic cell types

Predicted cell-cell signaling was run using dominoSignal (v 1.5.0) (**30**,**31**). Ligand-receptor pairs, including multi-subunit receptor complexes, were taken from CellPhoneDB (v 4.0.0) converted to mouse orthologs. dominoSignal objects were built separately for each sample, using the major cell type annotations found in Figure 1. For each sample, the expression was scaled across cells, and objects were created with create_domino() using TF activity scores as features, without removing receptor dropouts (remove_rec_dropout = FALSE). Signaling networks were built with build_domino() without limiting the number of TFs per cluster or receptors per TF (max_tf_per_clust = Inf, max_rec_per_tf = Inf). Sender-specific ligand-receptor linkages were added to each object with add_intercellular_linkages() from dominoSignal’s differential signaling functions (**31**), and per-sample linkages were combined with summarize_linkages(). Default parameters were used unless otherwise specified.

**Figure 1:**
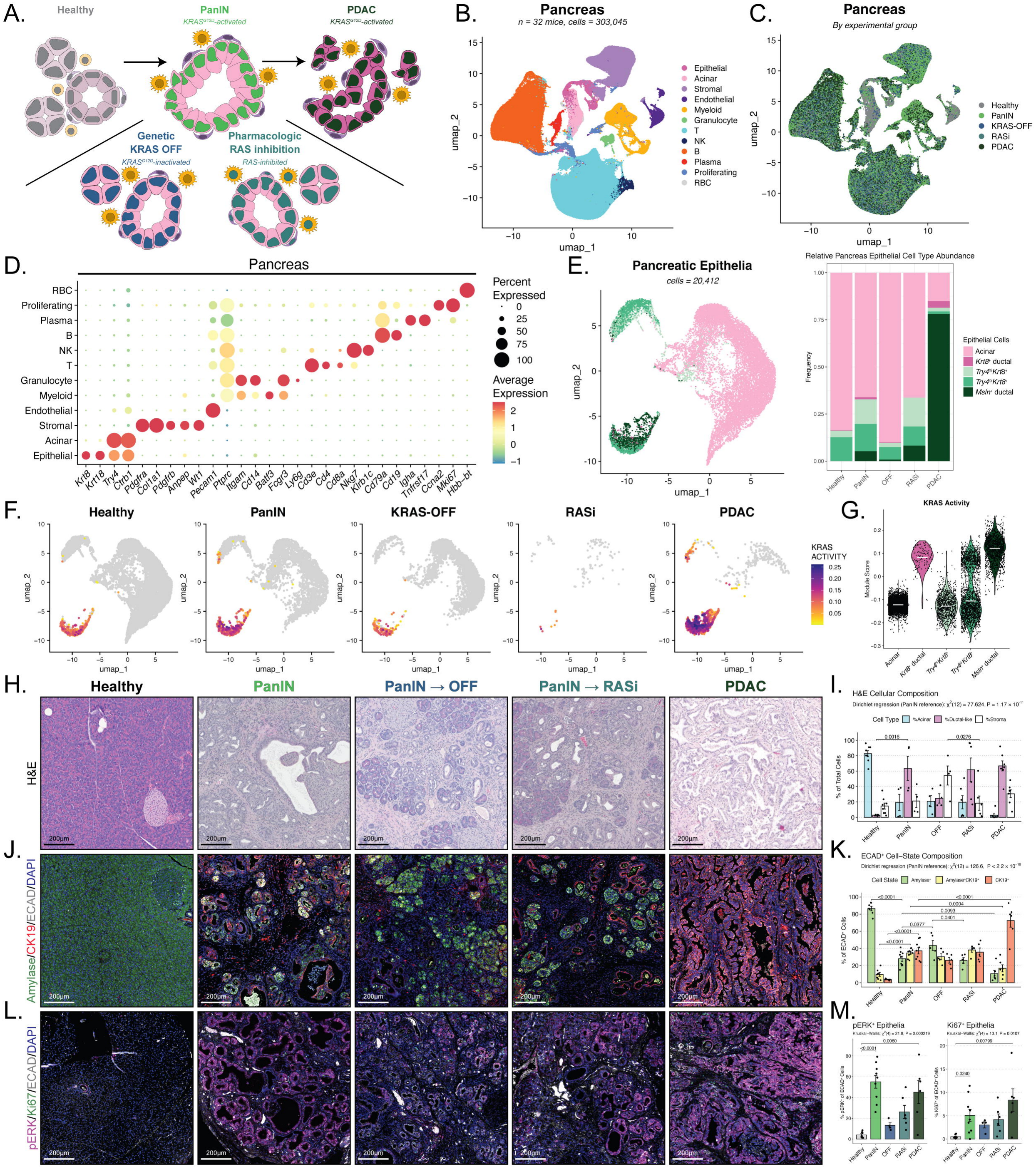
Genetic KRAS inactivation and pharmacologic RAS inhibition reduce downstream MAPK signaling. A) Schematic of experimental conditions found within the pancreas single cell object in (B). B) Uniform manifold approximation projection (UMAP) of all cells in the pancreas object grouped by broad cell types (n = 32 mice, cells = 303,045). C) UMAP of all cells in the pancreas object grouped by experimental condition: Healthy (n = 7 samples/10 mice), PanIN (n = 7 samples/10 mice), KRAS-OFF (n = 4 samples/3 mice), RASi (n = 4 samples/4 mice), and PDAC (n = 5 samples/5 mice). D) Dot plot of marker genes used to label clusters. E) UMAP of subclustered pancreatic epithelial cells (cells = 20,412) and relative abundance bar plot of epithelial cell subtypes grouped by experimental condition. F) Feature plot of KRAS activity defined as the module score of the MSigDB HALLMARK_KRAS_SIGNALING_DN subtracted from the HALLMARK_KRAS_SIGNALING_UP score. Only positive values are colored. G) Violin plot of KRAS activity described in (F) grouped by epithelial cell subtype. H) Representative hematoxylin and eosin (H&E) images of all experimental conditions. Scale bar = 200 μm. I) Quantification of H&E cellular composition from whole pancreas slide scans using image-based tissue classification. Bar plots show the percentage of total cells classified as acinar, duct-like, or stroma across experimental conditions. Each point represents an individual pancreas. Bars indicate mean ± SEM. Experimental condition composition differences were tested using Dirichlet regression with the PanIN condition used as the reference group (χ²(12) = 77.624, P = 1.17 × 10^-11^). Significant (Tukey-adjusted p-value < 0.05) pairwise comparisons are shown. J) Representative immunofluorescence images for amylase (green), cytokeratin-19 (CK19; red), E-cadherin (ECAD; white), and DAPI (blue) of all experimental conditions. Scale bar = 200 μm. K) Quantification of epithelial cell state composition from whole pancreas slide scans using image-based cell type classification. Bar plots show the percentage of total cells classified as amylase^+^, amylase^+^CK19^+^, or CK19^+^ across experimental conditions. Each point represents an individual pancreas. Bars indicate mean ± SEM. Experimental condition composition differences were tested using Dirichlet regression with the PanIN condition used as the reference group (χ²(12) = 126.6, P < 2.2 × 10^-16^). Significant (Tukey-adjusted p-value < 0.05) pairwise comparisons are shown. L) Representative immunofluorescence images for phospho-ERK (pERK; magenta), Ki67 (green), E-cadherin (ECAD; white), and DAPI (blue) of all experimental conditions. Scale bar = 200 μm. M) Quantification of pERK^+^ or Ki67^+^ epithelia from whole pancreas slide scans using image-based cell type classification. Each point represents an individual pancreas. Bars indicate mean ± SEM. Experimental conditions were compared using a Kruskal-Wallis test (pERK: χ²(4) = 21.8, P = 0.000219; Ki67: χ²(4) = 13.1, P = 0.0107) with Dunn’s post-hoc comparisons. Significant (Benjamini-Hochberg adjusted p-value < 0.05) pairwise comparisons are shown.

To compare signaling across disease progression, linkages were restricted to major tissue cell types (excluding proliferating and red blood cells) and samples from Healthy (n = 7), PanIN (n = 9), and PDAC (n = 5) mice. For each receiving cell type, the presence of each sender-specific ligand-receptor linkage was compared between groups using a Fisher’s exact test (test_differential_linkages()). For linkages sent by epithelial (ductal and acinar) cells, the number of distinct linkages to each receiving cell type detected in at least one sample of a condition was divided by the number of samples in that condition and displayed as a Cleveland dot plot. Results are displayed in **Supplemental Table 1**.

#### Cell-cell signaling: epithelial, fibroblasts, monocytes/macrophages, and lymphocyte population

Using finer cell labels, dominoSignal was run on the following cell populations: KRAS-high epithelial cells or other epithelial cells (see criteria above), fibroblasts, monocytes, *Ccr2*^+^ macrophages, resident macrophages, CD4 T cells, CD8 T cells, Tregs, γδ T cells, NKT cells, NK cells and ILC2s. Per sample objects were created as above, except with a TF enrichment threshold of 0.05 and a minimum receptor expression in 5% of cells of the receiving cluster. Sender-specific linkages were added and summarized as above.

For treatment comparisons, analyses were restricted to iKRAS^G12D^ mice and controls (Healthy, n = 7; PanIN, n = 7; KRAS-OFF, n = 4; RASi, n = 4). Receiving clusters absent from a sample were included as empty entries so that all samples contributed to each test. For each receiving cluster, the number of samples in which each sender-specific ligand-receptor interaction was predicted was compared between groups using Fisher’s exact test with Benjamini-Hochberg adjustment within each receiving cluster. Interactions were classified as lost under both interventions if predicted in at least 70% of PanIN mice and at most 25% of mice in each treatment group. Interactions were considered gained if predicted in at most 30% of PanIN mice and at least 75% of mice in both treatment groups. Interactions were considered stable if predicted in most mice of every group without a significant difference. Sender ligand expression was extracted from each sample’s dominoSignal signaling matrices, which report each sender cluster’s mean scaled expression of the ligand within the sample, and averaged across mice in which the interaction was predicted.

### CoGAPS analysis of stromal and myeloid cells

#### Input data

For each compartment, cells were split by sample and highly variable genes were identified in each sample after log-normalization using Seurat version 5.5.1 (**21**,**22**). The resulting list of genes was used to generate a log-normalized expression matrix for each compartment (stromal, 7,991 genes across 44,616 cells; myeloid, 9,620 genes across 20,867 cells).

#### Selection of the number of patterns

To determine the number of patterns for CoGAPS, we performed a rank survey using the Fast and Versatile Non-Negative Matrix Factorization, NNLM version 0.4.4 (**32**) R package, which has a gradient-based model that converges to a local minimum faster than the global minimum for the sparse model enabled by the Markov chain Monte Carlo sampling employed in CoGAPS. The log-normalized expression matrix was input to NMF using the mean squared error loss and sequential coordinate descent (α = 0.4, 0.6; maximum iterations = 300) at *k* = 8, 12, 15, 18, 22, 26, 30, 35, 40. For each *k* value, we calculated the relative improvement in reconstruction error compared to the previous *k* in order to select the k value beyond which improvements diminished (k = 18 was chosen for both stromal and myeloid cells).

#### CoGAPS

CoGAPS version 3.30.0 (**33**,**34**) was run separately for each compartment. CoGAPS was also run on the log-normalized expression matrix generated above to infer both gene and cell weights associated using the 18 pattern dimensionality inferred from NNLM. In these estimates, CoGAPS was run for 50,000 iterations using single-cell distributed mode with 32 subsets and sparse optimization, with the seed set to 42. In distributed mode, patterns are learned independently within each subset and matched across subsets. Accordingly, only patterns that are consistently reproduced across subsets are retained. CoGAPS returned 18 patterns for stromal cells and 17 patterns for myeloid cells. Each pattern was annotated based on its uniquely associated genes using its pattern marker genes (patternMarkers, threshold = “all” (**35**)).

#### Transfer learning of pancreatic CoGAPS pattern to lung and liver

Pancreas-derived fibroblast and monocyte/macrophage CoGAPS patterns were projected onto lung and liver using projectR (v 1.26.0) (**36**,**37**). The gene-by-pattern amplitude matrices containing gene weights for each pattern were extracted from the pancreatic CoGAPS objects using getFeatureLoadings. For each target tissue and compartment, we limited the CoGAPS feature loadings matrix and the log-normalized expression matrix (found in the data layer of the Seurat RNA assay) to the genes captured in both. projectR then estimated the weight of each pancreas-derived pattern in every cell by least-squares regression of the cell’s expression profile on the pattern amplitudes. The projected weights were stored as per-cell metadata.

#### Dominant program assignment

Programs were assigned to a cell type based on their mean activity across all cell types within their compartment (stromal or myeloid). Fibroblast programs were defined as those with the highest mean activity in fibroblasts among all stromal cell types. Monocyte/macrophage patterns were those with the highest mean activity in monocytes, *Ccr2*^+^ macrophages, or resident macrophages among all myeloid cells. Programs attributed to technical variation or contamination were excluded (fibroblasts: P3 and P16; monocytes/macrophages: P3, P10, P13, P15). Within each compartment (fibroblasts, monocytes, *Ccr2*^+^ macrophages, resident macrophages), the activity of each program was divided by its 99^th^ percentile across all cells in the compartment to put the programs within a common scale. Each cell was assigned the program with the highest scaled activity if that value was at least 0.25 and at least 1.1 times the second-highest program. Cells that did not meet those thresholds were labeled “Unassigned.”

Dominant programs in the lung and liver were assigned using the projected weights, following the pancreas procedure with 3 major differences. First, because projected weights, unlike CoGAPS weights, can be negative, we set all negative values to zero. Second, a detection filter removed programs that were poorly detected after projection. Any program with a positive projected weight in fewer than 50% of cells in the compartment was treated as not detected in that tissue and excluded from assignment. Third, a program could only be called dominant if its unscaled projected weight was also positive. Cells that did not meet that criteria were labeled “Unassigned.”

#### Principal component analysis

To summarize the fibroblast and monocyte/macrophage microenvironment of each sample, CoGAPS pattern weights from fibroblasts (patterns 1, 4, 5, 7, 10-15) and monocytes/macrophages (patterns 4, 6, 8, 9, 11, 12, 17) were averaged per sample within their specified compartment (fibroblasts or monocytes/macrophages. Mean pattern weights were log1p-transformed, and principal component analysis was performed on the healthy, PanIN, and PDAC mice only. (prcomp() in base R’s stats package, with each program centered and scaled to unit variance). KRAS-OFF and RASi mice were not used to define the principal components; their program activities were centered and scaled using the means and standard deviations of the healthy, PanIN, and PDAC mice and projected onto the same components (predict() in base R’s stats package).

### Visualization of CoGAPS Programs

#### Dominant programs

Dominant programs were assigned to fibroblasts or monocytes and macrophages as described above. For alluvial plots, the percentage of each mouse’s cells assigned to each dominant program was calculated and averaged within groups. Programs accounting for each least 5% of cells in at least one group of a panel are shown. The R package ggalluvial (v. 0.12.6) was used (**38**). For monocytes and macrophages, composition was calculated separately for each cell type, and each block was labeled with its cell type. Programs selected for detailed analysis were the most abundant dominant programs present in PanIN and PDAC based on the mean percentage of cells assigned to each program per mouse.

#### Marker gene heatmaps

For each selected program, ten genes were chosen from its CoGAPS pattern gene markers (patternMarkers; threshold = “all”). For each mouse, mean log-normalized expression for each gene was calculated across the cell type of interest, scaled across mice for each gene, and displayed with mice grouped by stage (Healthy, PanIN, PDAC) using the R package ComplexHeatmap (v. 2.26.1) (**39**). To limit the influence of extreme values, color scales were anchored at the 5^th^ percentile of negative values and the 95^th^ percentile of positive values.

#### Program activity boxplots

For each sample, the mean activity was calculated across fibroblasts or monocytes/macrophages and displayed as boxplots, with dashed lines at the Healthy and PanIN medians. Groups were compared using linear models on log1p-transformed activity, with PanIN as the reference group. P-values were adjusted using the Benjamini-Hochberg procedure across all programs within each comparison and only statistically significant (adj. p ≤ 0.05) comparisons are shown. Boxplots show untransformed activity.

## Results

### Genetic KRAS inactivation and pharmacologic RAS inhibition reduce downstream MAPK signaling

We generated a large scRNA-seq atlas of 303,045 cells from 32 mice spanning healthy pancreas, KRAS^G12D^-driven pancreatic intraepithelial neoplasia (PanIN), and KRAS^G12D^-driven PDAC, together with two one-week interventions at the PanIN stage: genetic KRAS^G12D^ inactivation (KRAS-OFF) and pharmacologic RAS inhibition (RASi) using the preclinical compound, RMC-7977 (**Fig. 1A**). Mice included pancreatic pre-cancer and cancer models, including our iKRAS (*Ptf1a-Cre;Tet-O-Kras^G12D^;Rosa26^rtTa/rtTA^*) or iKRAS;p53 (*Ptf1a-Cre; Tet-O-Kras^G12D^; Rosa26^rtTa/rtTA^; Trp53^R172H/+^*) models, which allow inducible and reversible expression of KRAS^G12D^ specifically in the pancreas using doxycycline (**4**), and non-inducible *Ptf1a-Cre;LSL-Kras^G12D^* (KC) or *Ptf1a-Cre;LSL-Kras^G12D^;Trp53^R172H/+^* (KPC) mice (**40**,**41**). Data were batch corrected and analyzed using the Seurat pipeline (**22**). Uniform manifold approximation projection (UMAP) visualization showed expected cell types including epithelial, immune, and stromal cells across all 5 conditions (**Fig. 1B-D; Supplemental Fig. 1A-B**).

We then subclustered acinar and epithelial cells and labeled them based on known acinar and ductal markers (**Supplemental Fig. 1C-D**). We identified a large acinar population, which predominated the Healthy pancreas followed by the KRAS-OFF condition; a small *Krt8*^+^ ductal population most likely identifying normal ducts; two mixed acinar and ductal populations identified as *Try4*^hi^*Krt8*^+^ and *Try4*^lo^*Krt8*^+^; and lastly, a disease-specific *Msln*^+^ ductal population classified by expression of the known tumor antigen mesothelin (**42**) (**Fig. 1E**). Additionally, we derived a KRAS activity score using the difference of the Hallmark KRAS Signaling Down gene signature subtracted from the Hallmark KRAS Signaling Up gene signature (**Supplemental Fig. 1E-F**). The *Msln*^+^ ductal population within the PDAC condition most highly expressed the KRAS activity score (**Fig. 1F-G**).

Next, we assessed the cellular composition of each experimental group using hematoxylin and eosin (H&E) staining (**Fig. 1H**). Broadly, this showed results very similar to our scRNA-seq, with healthy pancreas mostly made up of acinar tissue and a significant increase in ductal-like cells in all other conditions. Interestingly, we noted a significant increase in stroma within the OFF condition compared to PanIN, which could be due to significant remodeling with KRAS inactivation (**Fig. 1I**). We then characterized the acinar and ductal compartments using immunofluorescence (IF) staining for amylase, an acinar cell marker; cytokeratin-19 (CK19), a ductal cell marker; and E-cadherin (ECAD), a marker of all epithelial cells (**Fig 1J**). Again, this analysis showed expected results, with Healthy mostly comprised of amylase^+^ECAD^+^ cells, PDAC mostly comprised of CK19^+^ECAD^+^ cells, and PanIN acting as an intermediate between the two, with a sizeable population of double-positive amylase^+^CK19^+^ECAD^+^ cells. Notably, when comparing OFF and RASi groups, RASi retained a relative abundance of ECAD+ cells similar to the PanIN group, while OFF appeared to start remodeling, with a significant increase in amylase^+^ECAD^+^ cells over both the PanIN and RASi groups (**Fig. 1K**). Lastly, we assessed KRAS activation through IF staining for phospho-ERK (pERK), a functional readout of the MAPK signaling pathway; Ki67, a marker of proliferation; and ECAD (**Fig. 1L**). Quantification of pERK^+^ECAD^+^ cells illustrated a significant increase in KRAS activation in PanIN and PDAC epithelia compared to Healthy. There was a trending decrease in pERK^+^ECAD^+^ cells within OFF and RASi, though visually the OFF condition appeared to more effectively decrease KRAS activation compared to RASi. Similarly, Ki67^+^ECAD^+^ cells were significantly increased in both PanIN and PDAC compared to Healthy, with no significant change in either OFF or RASi when compared to PanIN (**Fig. 1M**). Overall, this illustrates that our cohort of mice faithfully recapitulate previously shown KRAS-driven epithelial cell progression and reprogramming, giving a good baseline to classify the role of the RAS inhibitor on the pancreatic microenvironment.

### Distinct fibroblast programs emerge during PDAC progression

Next, we sought to explore epithelial-derived signaling with the microenvironment throughout PDAC progression. For this, we utilized dominoSignal (**31**), a cell-cell communication package that uses transcription factor activation to call receptor-ligand linkages. Using dominoSignal’s differential cell signaling functionality, we plotted average interactions coming from acinar and ductal cells to all other cells across Healthy, PanIN, and PDAC conditions (**Supplemental Fig. 1H**). Stromal and endothelial cells received the most epithelial-derived signals at each timepoint, and both increasingly received signals across pancreatic cancer progression. For that reason, we subclustered stromal and endothelial cells and named them according to cell type (**Fig. 2A; Supplement Fig. 2A**).

**Figure 2:**
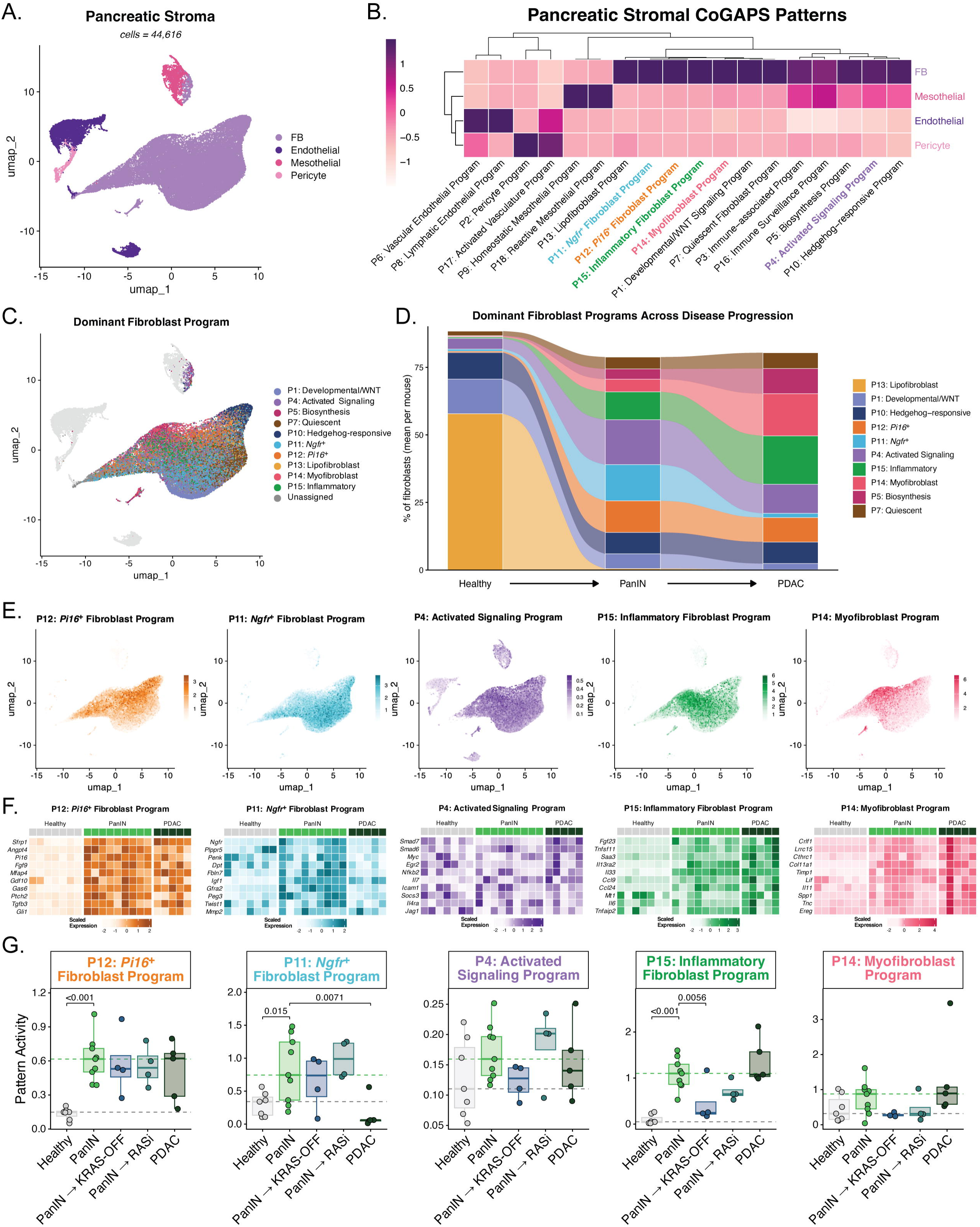
Distinct fibroblast programs emerge during PDAC progression. A) UMAP of subclustered stromal cells grouped by stromal cell subtype (cells = 44,616). B) Heatmap of mean activity of each CoGAPS pattern by stromal cell subtype, scaled by pattern. Fibroblast programs that are further examined are indicated. C) UMAP of fibroblasts colored by dominant program. D) Dominant fibroblast patterns across disease progression, shown as the mean percentage of fibroblasts per mouse in each group. Programs reaching 5% in at least one group are shown. E) Feature plots of activity of each indicated program. F) Heatmaps of mean expression of selected pattern marker genes, scaled across mice for each gene. Columns are individual samples grouped by condition. G) Box plots of program activity per mouse, calculated as the mean activity across all fibroblasts. Dashed lines indicate the Healthy and PanIN medians. Each point represents a sample. Groups were compared using linear models on log1p-transformed activity with PanIN as the reference. Significant (Benjamini-Hochberg adjusted p-value < 0.05) pairwise comparisons are shown.

Then, in order to examine functional states present within the stroma, we ran Coordinated Gene Activity in Pattern Sets (CoGAPS) (**34**,**43**), a non-negative matrix factorization pipeline that allows downstream inference of biological process activity. CoGAPS requires the number of patterns (*k*) to be specified in advance, which were identified to be 18 based on sampling across dimensions (**see Methods** (**32**), **Supplemental Fig. 2B**). We then named each pattern according to pattern marker genes and cell type expression using previously established methods (**35–38**). Some patterns were defined simply by a specific cell type, such as Pattern 2 (P2), which was defined by pericyte-specific markers (**Supplemental 2A**). However, most fibroblast-associated patterns represented functional states (**Fig. 2B**). As such, we decided to more closely examine programs within the fibroblast compartment.

Importantly, CoGAPS gives each cell an activity score for every pattern rather than a single defining program, so individual cells often express many patterns simultaneously. Therefore, to summarize the composition of fibroblast states, we assigned each fibroblast to its dominant program, which was defined as the program with the highest activity relative to that program’s distribution across all fibroblasts. Cells without a clearly dominant program were named “unassigned,” and programs attributed to technical variation or contamination were excluded (**Fig. 2C**). We then looked at the dominant fibroblast programs across pancreatic cancer progression, normalizing per mouse to account for difference in total number of fibroblasts (**Fig. 2D**). In the healthy pancreas, lipofibroblasts (P13) were by far the most abundant. By the PanIN stage, we saw a huge increase in the heterogeneity of fibroblast states, including the appearance of previously described myofibroblasts (P14), inflammatory fibroblasts (P15), and *Pi16*^+^ universal fibroblasts (P12) (**44–46**). Additionally, we saw the appearance of two relatively transient populations that were most dominant in PanIN fibroblasts: *Ngfr*^+^ fibroblasts (P11) and activated signaling fibroblasts (P4). In PDAC fibroblasts, we observed further expansion of the myofibroblast (P14) and inflammatory fibroblast (P15) states.

We then wanted to more deeply interrogate the pattern activity of the most dominant fibroblast programs in PanIN and PDAC (**Fig. 2E-G**). The *Pi16*^+^ fibroblast program (P12) was characterized by *Pi16*, *Sfrp1*, and *Angpt4*. Its pattern markers also included Hedgehog signaling target *Gli1* and transmembrane receptor *Ptch2*. Pattern activity significantly increased from Healthy to PanIN and remained stably elevated in PDAC. Neither KRAS-OFF nor RASi decreased *Pi16*^+^ fibroblast program (P12) activity back to baseline. Notably, our previous work has shown that *Gli1*^+^ fibroblasts make up a small proportion of resident pancreatic fibroblasts; upon disease initiation, *Gli1*^+^ fibroblasts expand dramatically and have been shown to facilitate disease through recruitment of macrophages (**47–49**). The *Ngfr*^+^ fibroblast program (P11), defined by pattern markers *Ngfr*, *Penk*, and *Dpt*, appeared to mark a transient population most abundant at the PanIN stage, as its activity significantly increased from Healthy to PanIN and then significantly decreased from PanIN to PDAC. Additionally, P11 activity was stable in the KRAS-OFF and RASi conditions. This agrees with previous work showing that *Ngfr*^+^ fibroblasts are associated with chronic pancreatitis and regions of acinar-to-ductal metaplasia but are depleted in areas of tumor invasion (**50**,**51**). Because neither the *Pi16*^+^ fibroblast (P12) nor the *Ngfr*^+^ fibroblast (P11) program responded to KRAS inactivation/inhibition, both appear to be more closely linked to disease state than to ongoing KRAS activation.

In contrast, the activated signaling program (P4), defined by pattern markers including *Myc*, *Nfkb2*, and the TGFβ feedback regulators *Smad6* and *Smad7* (**52–54**), responded differently to the two interventions. While KRAS-OFF showed a trending decrease in pattern activity, activated signaling program (P4) activity trended above PanIN levels with RASi, a difference we examine further below (**Fig. 4**).

Finally, two programs resembled well-characterized cancer-associated fibroblast (CAF) subtypes. The inflammatory program (P15), whose pattern markers included *Il33*, *Il6*, and *Tnfsf11*, closely resembled inflammatory CAFs (iCAFs) (**45**,**46**,**55**). Inflammatory program (P15) activity was nearly absent in healthy pancreatic fibroblasts, increased significantly at the PanIN stage, and stayed elevated through progression to PDAC. Interestingly, while treatment with RASi reduced inflammatory program (P15) activity, only genetic KRAS-OFF significantly decreased P15 activity. The myofibroblast program (P14) closely resembled myofibroblastic CAFs (myCAFs), with pattern markers including *Crlf1*, *Cthrc1*, and *Spp1* (**45**,**46**,**55**). Similar to the inflammatory program (P15), the myofibroblast program (P14) showed elevated activity in PanIN and PDAC compared to Healthy; however, both KRAS-OFF and RASi reduced program activity back to Healthy levels. Together, these results illustrate that fibroblast programs arising during early neoplasia differ in their dependence on KRAS and in their responses to genetic KRAS inactivation versus pharmacologic RAS inhibition.

### PDAC progression is accompanied by expansion of distinct myeloid programs

Given that myeloid cells were also a top receiver of epithelial-derived signals (**Supplemental Fig. 1H**), we also wanted to investigate their functional states across disease progression. First, we subclustered myeloid and granulocyte populations from the larger dataset and named them according to cell type (**Fig. 3A; Supplemental Fig. 3A**). Examination of myeloid cell relative abundance revealed an increase in both bone marrow-derived *Ccr2*^+^ macrophages and monocytes over time, in line with previous work showing oncogenic KRAS drives myeloid infiltration into the pancreas (**3**,**56**). Moreover, both the KRAS-OFF and RASi conditions showed a reduction in the relative abundance of monocytes and *Ccr2*^+^ macrophages. We also noted that the KRAS-OFF condition had the largest relative abundance of neutrophils, while RASi treatment had the largest relative abundance of active dendritic cells, potentially indicating differential modes of myeloid reprogramming with RAS perturbation.

**Figure 3:**
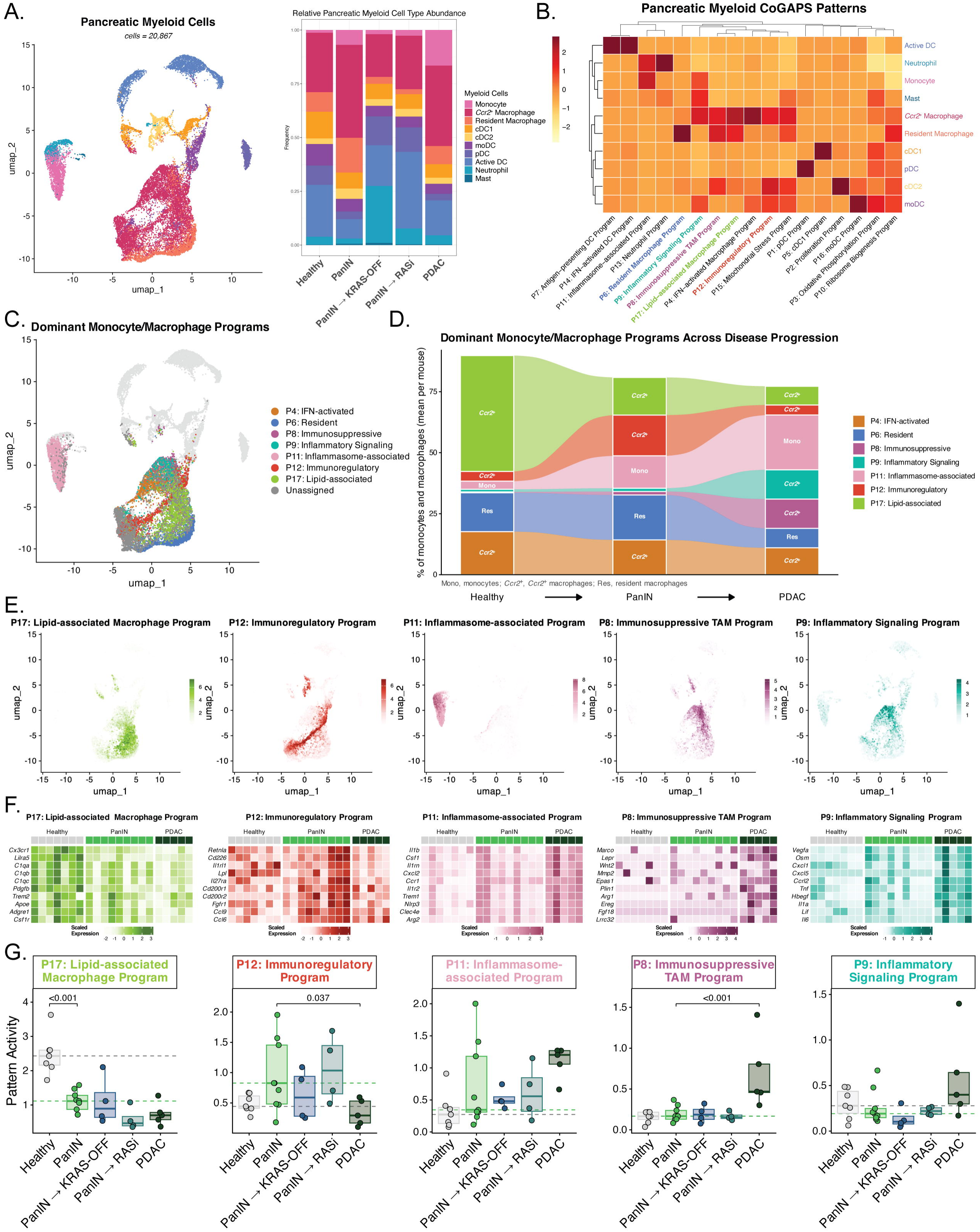
PDAC progression is accompanied by expansion of distinct myeloid programs. A) UMAP of subclustered myeloid cells grouped by myeloid cell subtype (cells = 20,867) (left), and relative abundance bar plot of myeloid cell subtypes grouped by experimental condition (right). B) Heatmap of mean activity of each CoGAPS pattern by myeloid cell subtype, scaled by pattern. Fibroblast programs that are further examined are indicated. C) UMAP of monocytes and macrophages colored by dominant program. D) Dominant monocyte and macrophage patterns across disease progression, shown as the mean percentage of monocytes and macrophages per mouse in each group. Programs reaching at least 10% of their own cell type and 5% of all monocytes and macrophages in at least one group are shown. Blocks are labeled by cell type (Mono = monocytes; *Ccr2*^+^ = *Ccr2*^+^ macrophages; Res = resident macrophages). E) Feature plots of activity of each indicated program. F) Heatmaps of mean expression of selected pattern marker genes, scaled across mice for each gene. Columns are individual samples grouped by condition. G) Box plots of program activity per mouse, calculated as the mean activity across all monocytes and macrophages. Dashed lines indicate Healthy and PanIN medians. Each point represents a sample. Groups were compared using linear models on log1p-transformed activity with PanIN as the reference. Significant (Benjamini-Hochberg adjusted p-value < 0.05) pairwise comparisons are shown.

To investigate the functional state present within myeloid cells, we ran CoGAPS using the same methods defined for the stromal cells (see **Methods**; **Supplemental Fig. 3B**). Of the 18 patterns requested, only 17 were reproduced consistently across subsets of cells and retained by CoGAPS in the final result, further demonstrating the robustness of our dimensionality selection. Each pattern was named according to its pattern marker genes and cell type expression (**57–62**). As with stromal cells, some patterns were specific to a cell type rather than a functional state, such as Pattern-5, which was defined by type 1 conventional dendritic cell (cDC1) markers (**Supplemental Table 3**). Based on the known role of macrophages in pancreatic cancer progression, we decided to more deeply interrogate programs associated with macrophages and their precursor, monocytes (**3,63–67**).

As with fibroblasts, we assigned each macrophage/monocyte to its dominant program, defined as the program with the highest normalized activity. Cells without a clearly dominant program were named unassigned, and programs attributed to technical variation or contamination were excluded (**Fig. 3C**). We then compared dominant programs across pancreatic cancer progression, indicating the cell type that contributed to each program’s dominance (**Fig. 3D**). In the healthy pancreas, *Ccr2*^+^ macrophages dominant for the lipid-associated macrophage program (P17) were most abundant. At the PanIN stage, we saw a decrease in this population and an increase in *Ccr2*^+^ macrophages dominant for the immunoregulatory program (P12) and monocytes dominant for the inflammasome-associated program (P11). Interestingly, at the PDAC stage, the immunoregulatory *Ccr2*^+^ macrophage population decreased, suggesting a state largely specific to PanIN, while *Ccr2*^+^ macrophages dominated by the inflammatory (P9) and immunosuppressive (P8) programs emerged.

Next, we examined the activity of macrophage and monocyte programs most dominant at the PanIN and PDAC stages (**Fig. 3E-G**). The lipid-associated macrophage program (P17) was characterized by pattern markers including *Cx3cr1*, complement genes (*C1qa*, *C1qb*, *C1qc*), and *Trem2*. P17 activity significantly decreased from Healthy to PanIN and remained reduced in all other groups. TREM2^+^ macrophages have previously been associated with both tumor promotion (**63**,**67**) and tumor restraint (**68**) in pancreatic cancer. Notably, *Trem2* expression persisted in macrophages at the PanIN and PDAC stages despite the loss of P17 (**Supplemental Fig. 3C**). To account for this discrepancy, we examined the feature loadings of myeloid patterns and found that *Trem2* contributed almost equally to P17 and the immunosuppressive program (P8) (**Supplemental Fig. 3D**). Thus, *Trem2* is shared between a homeostatic macrophage state in the healthy pancreas and a tumor-associated macrophage (TAM) state, which may help explain conflicting reports of the function of TREM2 in pancreatic cancer.

The immunoregulatory program (P12), defined by pattern markers including *Retnla* (encoding the protein FIZZ1), *Ccl9*, and *Cd226*, showed a trending towards increase in activity from Healthy to PanIN and a significant decrease from PanIN to PDAC, suggesting this macrophage state is largely specific to early neoplasia. P12 activity also trended lower with KRAS-OFF, whereas it remained at or above PanIN levels with RASi. The inflammasome-associated program (P11), prevalent in monocytes with pattern markers including *Il1b*, *Csf1*, and *Ccr1*, had low activity in Healthy, variable activity among the PanIN mice, and consistently higher activity in PDAC, though none of these were statistically significant. Neither KRAS-OFF nor RASi significantly altered P11 activity.

The immunosuppressive TAM program (P8), defined by pattern markers *Arg1*, *Marco*, and *Epas1* (encoding the protein HIF2α), showed consistently low activity across all groups except for PDAC, which was significantly higher than PanIN. This indicates the immunosuppressive state is specific to established tumors. In contrast, the inflammatory signaling program (P9), characterized by inflammatory secreted factors including *Tnf*, *Il6*, and *Hbegf*, showed no significant differences across groups; its activity tended to be higher in PDAC but varied considerably between mice. Overall, these results show that monocyte and macrophage states shift progressively with disease from a homeostatic, lipid-associated state in the healthy pancreas, to an immunosuppressive TAM state in PDAC.

### Genetic KRAS inactivation and pharmacologic RAS inhibition share expansion of interferon-activated Ccr2^+^ macrophages

To further investigate the preliminary differences observed between pharmacologic RASi and genetic KRAS-OFF, we directly compared the two groups. We chose to focus specifically on iKRAS mice at the PanIN timepoint, including iKRAS mice treated with doxycycline for 16-17 weeks, at which point they have PanIN lesions but no tumor formation (“PanIN”), iKRAS mice treated with doxycycline for 16 weeks followed by one week OFF to genetically inactivate KRAS^G12D^ (“KRAS-OFF”), and iKRAS mice treated with doxycycline for 16 weeks followed by one week daily gavage of the RASi RMC-7977 to pharmacologically inhibit RAS signaling (“RASi”) (**Fig. 4A**).

**Figure 4:**
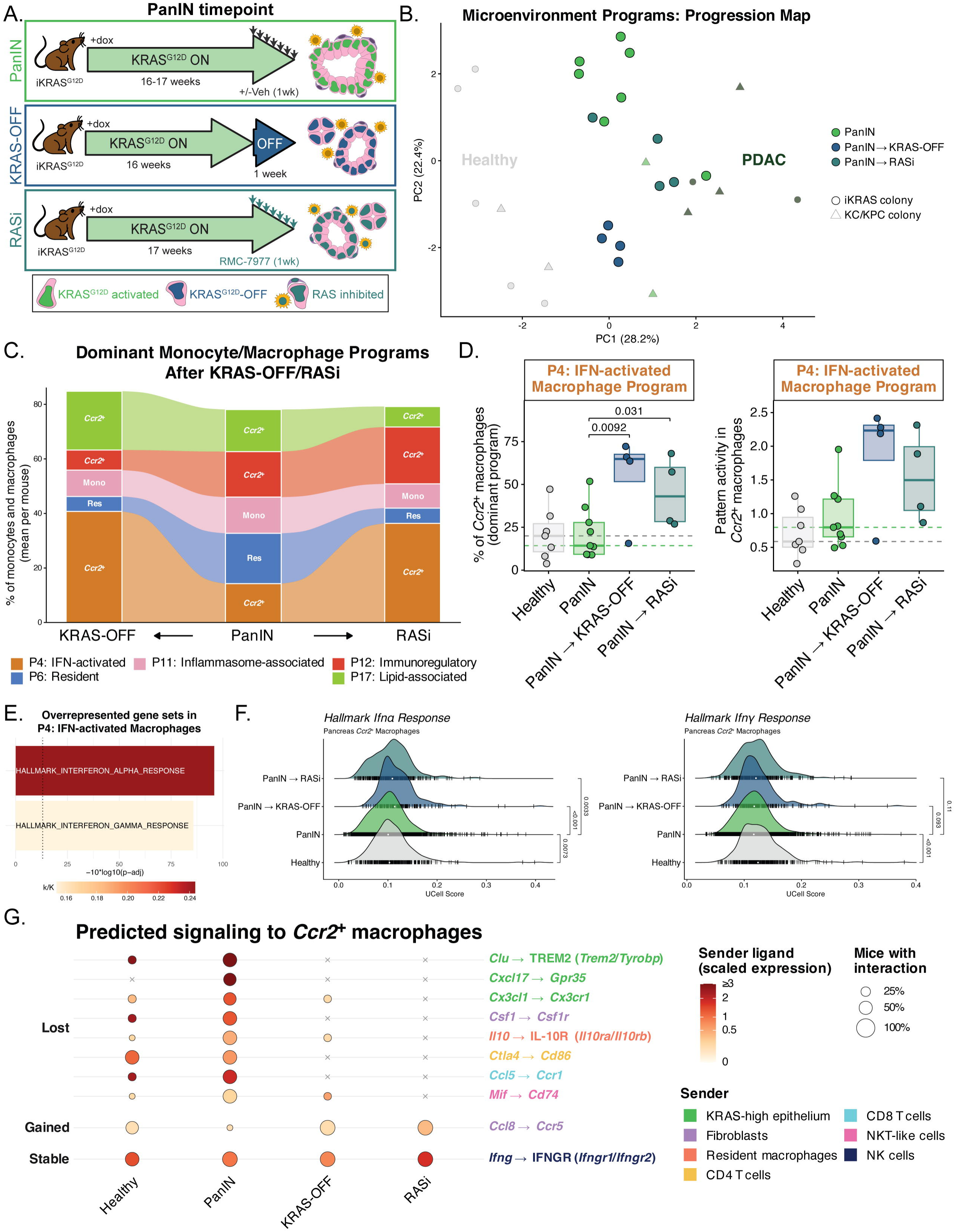
Genetic KRAS inactivation and pharmacologic RAS inhibition share expansion of interferon-activated Ccr2^+^ macrophages. A) Experimental scheme for “PanIN” (iKRAS^G12D^ mice maintained on doxycycline to induce pancreatic KRAS^G12D^ expression for 16-17 weeks), “KRAS-OFF” (iKRAS^G12D^ mice maintained on doxycycline for 16 weeks then taken OFF doxycycline for 1 week), and “RASi” (iKRAS^G12D^ mice maintained on doxycycline for 16 weeks then treated with RMC-7977 for 1 week). B) Principal component analysis (PCA) of per-mouse activity of fibroblast and monocyte/macrophage programs, fit on Healthy, PanIN, and PDAC samples, with KRAS-OFF and RASi samples projected onto the same axes. Each point is a sample. KC/KPC mice are included in the plot for reference. C) Dominant monocyte and macrophage programs after KRAS-OFF and RASi, shown as the mean percentage of monocytes and macrophages per mouse in each group. Programs reaching at least 10% of their own cell type and 5% of all monocytes and macrophages in at least one group are shown. Blocks are labeled by cell type (Mono = monocytes; *Ccr2*^+^ = *Ccr2*^+^ macrophages; Res = resident macrophages). D) Percentage of *Ccr2*^+^ macrophages with the dominant program P4 (left) and mean P4 activity in *Ccr2*^+^ macrophages (right), per mouse. Dashed lines indicate Healthy and PanIN medians. Each point represents a sample. Groups were compared using binomial mixed models (abundance) or linear models on log1p-transformed activity (activity), with PanIN as the reference. Significant (Benjamini-Hochberg adjusted p-value < 0.05) pairwise comparisons are shown. E) Hallmark gene sets overrepresented among P4 pattern marker genes. Color indicates the proportion of the gene set represented in the pattern (k/K). The dotted line indicates the significance threshold. F) Ridge plots of per-cell UCell scores for the Hallmark interferon alpha and interferon gamma response gene sets in *Ccr2*^+^ macrophages. White dots indicate experimental condition median. G) Predicted ligand-receptor interactions targeting *Ccr2*^+^ macrophages, grouped by whether they were lost, gained, or stable after both KRAS-OFF and RASi relative to PanIN. Dot size indicates the percentage of samples in which the interaction was predicted. Color indicates the mean scaled expression of the ligand in the sender population. x indicates interactions not predicted in any mouse of that group. Ligand-receptor labels are colored by sender cell type. Receptor complexes are shown with their subunit genes.

First, to get an overall sense of the microenvironment within the RASi and KRAS-OFF conditions, we averaged the CoGAPS pattern activity from both the fibroblast and macrophage/monocyte programs per sample and ran principal component analysis (PCA) on the Healthy, PanIN, and PDAC conditions using the pattern activity as the input. Average values of CoGAPS pattern activities for KRAS-OFF and RASi samples were then plotted on these axes (**Fig. 4B**). The first principal component (PC1, 28.2% variance) separated homeostatic programs, such as resident fibroblasts (P13) and lipid-associated macrophages (P17), from disease-associated programs, and ordered samples along disease progression from Healthy through PanIN to PDAC (**Supplemental Fig. 4A**). The second principal component (PC2, 22.4% variance) separated PanIN-associated programs from states that emerged after RAS withdrawal. Genetic KRAS-OFF shifted the microenvironment out of the PanIN region along PC2, but not back to the Healthy state along PC1, indicating that loss of epithelial KRAS remodeled the microenvironment without restoring homeostasis. In contrast, RASi samples remained largely within the PanIN region, shifting only modestly along PC2, indicating that pharmacologic RASi preserved much of the PanIN-associated microenvironment.

Next, we examined the dominant programs within the PanIN, KRAS-OFF, and RASi conditions, first focusing on macrophages and monocytes (**Fig. 4C**). Both KRAS-OFF and RASi significantly increased the abundance of Ccr2+ macrophages dominant for the IFN-activated program (P4) relative to PanIN. P4 activity showed a similar trend, although it was not significantly different from PanIN activity levels (**Fig. 4D**). We then further examined the pattern markers of P4, finding multiple genes overlapping with the Hallmark Interferon alpha response and Hallmark Interferon gamma response, including interferon-induced genes *Igs20* and *Ifi35*, as well as *Ifngr1* (**Fig. 4E; Supplemental Fig. 4B**). Additionally, to compare these interferon response signatures in *Ccr2*^+^ macrophages across conditions, we scored each cell for Hallmark gene signatures using UCell (**24**,**69**,**70**). Hallmark Interferon alpha response was significantly enriched in both KRAS-OFF and RASi compared to PanIN, whereas Hallmark Interferon gamma response showed only a trend towards enrichment with both interventions (**Fig. 4F**).

To identify potential sources of interferon, we examined expression of type I and type II interferon genes across all cell types. Type I interferon transcripts were rarely detected; *Ifng* was expressed mainly by NK cells followed by T cells (**Supplemental Fig. 4C**). To better resolve these populations, we subclustered T and NK cells and labeled them according to known marker genes (**Supplemental Fig. 4D**). We then included these cells in our subsequent cell-cell signaling analysis with dominoSignal (**30**,**31**). Predicted IFN-γ signaling from NK cells to *Ccr2*^+^ macrophages was consistently present across all conditions, occurring in most mice regardless of condition (**Fig. 4G**). In contrast, multiple predicted signals to *Ccr2*^+^ macrophages were lost upon KRAS-OFF and RASi. Among these lost signals were KRAS-high epithelial cells, which no longer signaled to *Ccr2*^+^ macrophages through Clusterin (*Clu*) to TREM2 (*Trem2/Tryobp*), which promotes immunosuppression and lipid-associated programs. Signaling through *Cx3cl1* to its receptor *Cx3cr1* was also lost; this chemokine, fractalkine, recruits myeloid cells in its soluble form and can retain them through adhesion in its membrane-bound form (**71**). Notably, resident macrophage signaling via *Il10*, which suppresses interferon-induced gene expression by preventing activation of STAT1 (**72**), was lost under both KRAS-OFF and RASi. One of the few signals gained under both interventions was fibroblast-derived Ccl8, an interferon-inducible chemokine that recruits monocytes (**73**), suggesting fibroblasts may also respond to interferon signaling after RAS withdrawal. Together, these results suggest that loss of signals that support alternative macrophage states and restrain interferon responses, rather than increase interferon signaling, may allow more *Ccr2*^+^ macrophages to adopt the IFN-activated (P4) state.

### Genetic KRAS inactivation and pharmacologic RAS inhibition diverge in their effects on fibroblasts

We next examined the fibroblast dominant programs after KRAS-OFF and RASi. Notably, fibroblast dynamics differed substantially between the two conditions (**Fig. 5A**). Specifically, genetic KRAS inactivation shifted fibroblasts towards quiescent (P7) and developmental signaling (P1, P10) programs, whereas pharmacological RASi largely preserved the PanIN fibroblast states while expanding the biosynthesis (P5) program. One exception was the myofibroblast (P14) program, which significantly increased in abundance from Healthy to PanIN and significantly decreased following KRAS inactivation. Although RASi did not significantly reduce abundance of the P14-dominant fibroblasts, it exhibited a similar downward trend. The P14 pattern activity mirrored these changes in abundance (**Supplemental Fig. 5A**).

**Figure 5:**
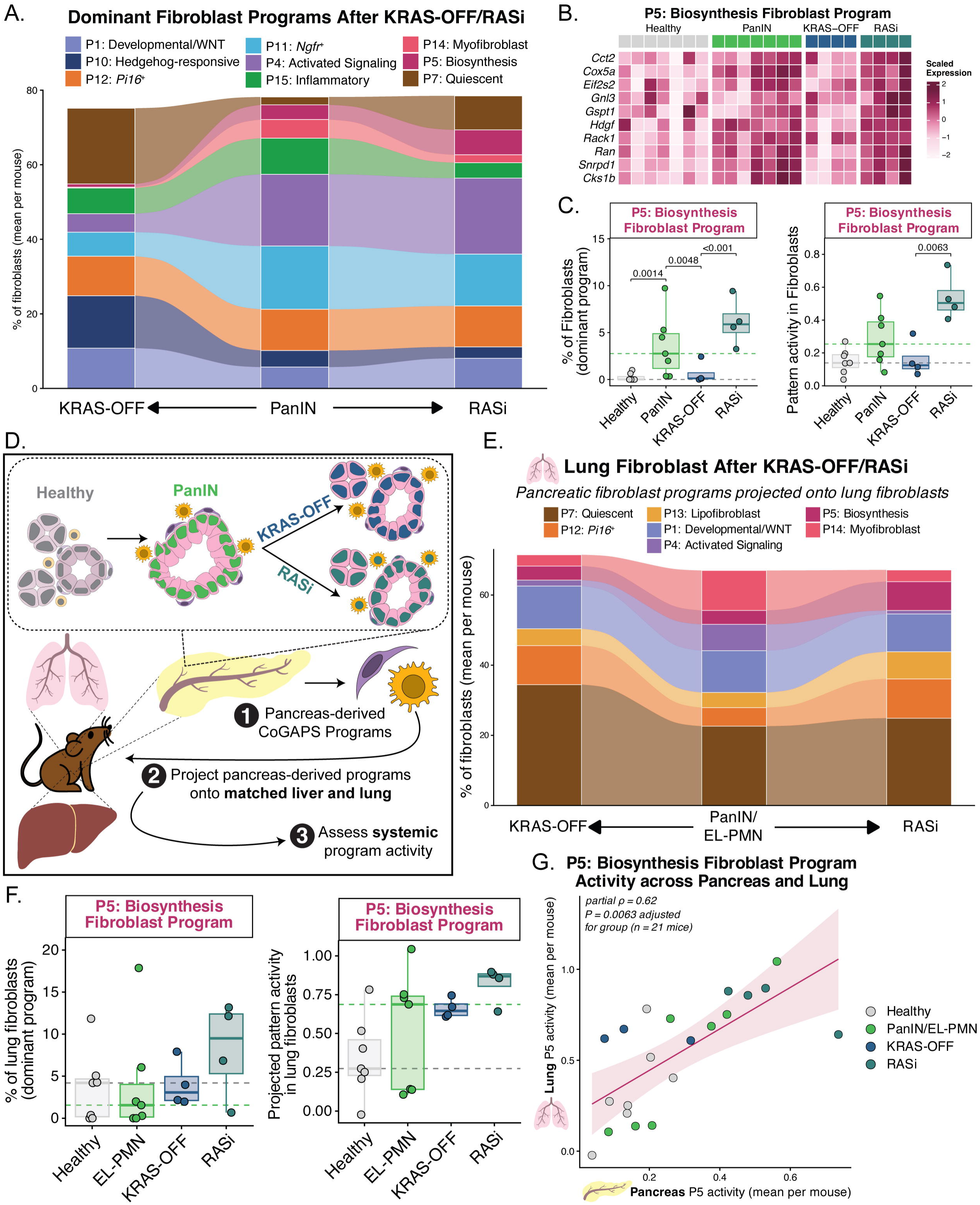
Fibroblast responses to genetic KRAS inactivation and pharmacologic RAS inhibition extend beyond the pancreas. A) Dominant fibroblast programs after KRAS-OFF and RASi, shown as the mean percentage of fibroblasts per mouse in each group. Programs reaching 5% in at least one group are shown. B) Heatmaps of mean expression of Program 5 pattern marker genes, scaled across mice for each gene. Columns are individual samples grouped by condition. C) Percentage of fibroblasts with the dominant program P5 (left) and mean P5 activity in fibroblasts (right), per mouse. Dashed lines indicate Healthy and PanIN medians. Each point represents a sample. Groups were compared using binomial mixed models (abundance) or linear models on log1p-transformed activity (activity), with PanIN as the reference. Significant (Benjamini-Hochberg adjusted p-value < 0.05) pairwise comparisons are shown. D) Schematic of pancreas-derived CoGAPS pattern projection onto matched lung and liver. Fibroblast and monocyte/macrophage CoGAPS programs were learned derived from murine pancreas (1) and then projected onto fibroblasts and monocytes/macrophages from matched lung and liver of the same mice (2) to assess program activity at sites without KRAS-driven lesions (3). Experimental groups within lung and liver include: Healthy, Early Lesion Premetastatic Niche (EL-PMN; the corresponding timepoint for PanIN), KRAS-OFF, and RASi. E) Dominant fibroblast programs in the lung after KRAS-OFF and RASi, shown as the mean percentage of fibroblasts per mouse in each group. Programs reaching 5% in at least one group are shown. F) Percentage of lung fibroblasts with the dominant program P5 (left) and mean projected P5 activity in fibroblasts (right), per mouse. Dashed lines indicate Healthy and EL-PMN medians. Each point represents a sample. Groups were compared using binomial mixed models (abundance) or linear models on projected activity (activity), with EL-PMN as the reference. No contrast reached significance. G) Mean P5 activity in pancreatic fibroblasts correlated with mean projected P5 activity in lung fibroblasts of the same mouse. Each point represents a sample. P5 was pre-specified from the pancreas analysis. Partial Spearman correlation = 0.62, P = 0.0063, adjusting for treatment group. Line and band show the unadjusted linear fit with 95% confidence interval.

The quiescent (P7) program was characterized by pattern markers associated with growth arrest such as *Ccng2* (cyclin G2), a negative regulator of cell cycle progression (**74**,**75**), the *Myc* antagonist *Mxi1*, and *Gas1* (**76**), and was broadly expressed across the fibroblast compartment (**Supplemental Fig. 5B**). P7-dominant fibroblasts represented only a small fraction of fibroblasts in the Healthy and PanIN groups but were significantly enriched in the KRAS-OFF condition compared to PanIN. Consistent with this expansion, P7 activity was also significantly increased in KRAS-OFF fibroblasts compared to PanIN (**Supplemental Fig. 5C**). Additionally, though not significant, the Hedgehog-responsive (P10) program also trended toward increased abundance and activity following KRAS inactivation – a reversion back to healthy levels – but this did not reach statistical significance (**Supplemental Fig. 5D**).

Meanwhile, the biosynthesis (P5) program was defined by genes involved with ribosome biogenesis and translation such as *Gnl3*, a nucleolar GTPase required for ribosome assembly (**77**), the translation initiation factor subunit *Eif2s2* (**78**), and the chaperonin subunit *Cct2*, which folds newly synthesized proteins (**79**) (**Fig. 5B**). Quantification revealed that both the abundance of P5-dominant fibroblasts and P5 program activity were increased in PanIN and subsequently reduced by genetic KRAS inactivation; in contrast, RASi fibroblasts exhibited significantly higher P5 abundance and activity (**Fig. 5C**). Consistent with the preservation of the PanIN fibroblast landscape following RASi, the activated signaling (P4) program remained elevated at PanIN levels in both abundance and activity but decreased following KRAS inactivation (**Supplemental Fig. 5E**).

To identify cellular signaling pathways that may contribute to these divergent fibroblast states, we next examined our predicted ligand-receptor interactions targeting fibroblasts (**Supplemental Fig. 5G**). A small set of interactions were lost following both KRAS-OFF and RASi, including *Dll1* from KRAS-high epithelium to *Notch2*, consistent with disruption of signaling previously implicated in pancreatic cancer progression (**80**,**81**). Genetic KRAS inactivation selectively eliminated several fibroblast-activating signals including autocrine *Ereg*-*Egfr* signaling and *Osm* signaling from *Ccr2*^+^ macrophages to *Osmr*, both of which have been implicated in maintaining fibroblast activation states that support pancreatic cancer progression (**82**,**83**). This reduction in fibroblast-activating signaling may contribute to the expansion of the quiescent (P7) fibroblast program.

Conversely, pharmacological RASi retained these fibroblast-activating signals while selectively eliminating effector signaling from lymphocytes, including *Ifng* from CD4 T cells and *Tnf* from CD8 T cells. Notably, recent studies have reported increased T cell infiltration with RAS inhibition; however, the most durable responses to RAS-targeted therapies require combination with immunotherapies (**84–86**). Together with the selective loss of T cell-derived effector signals, these findings suggest that pharmacologic RAS inhibition may promote lymphocyte accumulation without fully inducing effector T cell activation.

Lastly, fibroblasts within the RASi group, but not the KRAS-OFF group, exhibited restoration of signaling present under healthy conditions including autocrine *Bmp2*/*Bmp5* to BMPR, consistent with its previously described role in suppressing TGFβ-driven fibroblast activation and promoting fibrosis resolution (**87**). Together, these findings suggest that genetic KRAS inactivation and pharmacologic RAS inhibition establish distinct fibroblast states through different interactions. While loss of fibroblast-activating signals may promote quiescence following KRAS inactivation, restoration of homeostatic signaling, together with retention of fibroblast-activating signals, may contribute to the distinct fibroblast phenotype observed following RAS inhibition.

### Pancreas-derived transcriptional programs are shared across distant organs

Having identified pancreas-derived fibroblast and myeloid programs that distinguish disease state and RAS activation, we next asked whether these programs are detectable in distant organs. To address this question, we leveraged matched scRNA-seq data generated from the lungs and, for a subset of mice, the liver, from the same Healthy controls, PanIN-bearing (hereafter referred to as early lesion premetastatic niche – “EL-PMN”), KRAS-OFF, and RASi-treated mice used for pancreatic profiling in **Figure 4A**. This enabled us to determine whether pancreas-derived transcriptional programs were shared across distant tissues. We took our pancreas-derived programs from fibroblasts, monocytes, and macrophages, and projected them onto the scRNA-seq data from those cell types within lung and liver to assess systemic program activity (**Fig. 5D**).

Given that myeloid cells are commonly found in circulation, we first sought to determine whether the pancreas-derived macrophage and monocyte programs were also present in the lung and liver. As in the pancreas, we found that the Interferon-associated (P4) program was broadly represented among lung and liver *Ccr2*^+^ macrophages. While there was a modest increase in the proportion of P4-dominant *Ccr2*^+^ macrophages within the RASi group in both organs, we saw no significant differences in P4 abundance or projected activity across conditions in lung or liver *Ccr2*^+^ macrophages (**Supplemental Fig. 6A-D**).

We next examined whether pancreas-derived fibroblast programs were similarly represented in distant organs. While we were limited by the number of liver fibroblasts captured by our scRNA-seq, projection of the pancreatic fibroblast program onto lung fibroblasts revealed distinct program distributions across conditions (**Fig. 5E**). Consistent with pancreatic fibroblasts, the biosynthesis (P5) program was enriched in RASi-treated lungs relative to Healthy, EL-PMN, and KRAS-OFF. Quantification confirmed that both the proportion of P5-dominant fibroblasts and projected P5 activity were increased in the lungs of RASi-treated mice (**Fig. 5F**). Moreover, mean projected P5 activity in lung fibroblasts correlated with mean P5 activity in pancreatic fibroblasts from matched animals, indicating the biosynthesis (P5) program may reflect a systemic response to pharmacologic RAS inhibition (**Fig. 5G**).

Several additional pancreas-derived fibroblast programs exhibited similar trends following projection onto lung fibroblasts. Developmental/WNT signaling (P1)-dominant fibroblasts were significantly enriched in EL-PMN lungs relative to healthy tissue (**Supplemental Fig. 6E**), while the quiescent fibroblast program (P7) remained highest in KRAS-OFF lungs, mirroring its enrichment in KRAS-OFF pancreatic fibroblasts (**Supplemental Fig. 6F**). Likewise, the Hedgehog-responsive program (P10) was more abundant in Healthy lungs and decreased with disease progression (**Supplemental Fig. 6G**), whereas the activating signaling (P4) and myofibroblast (P14) programs showed only modest enrichment within the lungs of PanIN-bearing mice (**Supplemental Fig. 6H-I**).

Overall, these findings suggest that pancreas-derived transcriptional programs are shared across distant organs. While myeloid programs were broadly conserved across conditions, multiple fibroblast programs recapitulated the dynamics observed in the pancreas. Together, these results indicate that fibroblast responses to pan-RAS pathway perturbation extend beyond the pancreatic microenvironment and may reflect systemic remodeling of stromal cell states.

### Withdrawal of RAS inhibition reactivates tumor cell growth programs and promotes fibroblast remodeling in metastatic lungs

Finally, having identified systemically acting fibroblast programs associated with pharmacological RASi, and given the prevalence of metastatic disease among pancreatic cancer patients, we wanted to investigate how these states respond to RAS signaling in the context of metastasis. For this, we generated a scRNA-seq dataset from metastatic lung lesions containing disseminated pancreatic tumor cells collected prior to treatment (“Metastatic Lung”), following 2-3 weeks of RMC-7977 (“RASi”), or following 2 weeks of RMC-7977 then 1 week of drug withdrawal (“RASi Withdrawal”) (**Fig. 6A**).

**Figure 6:**
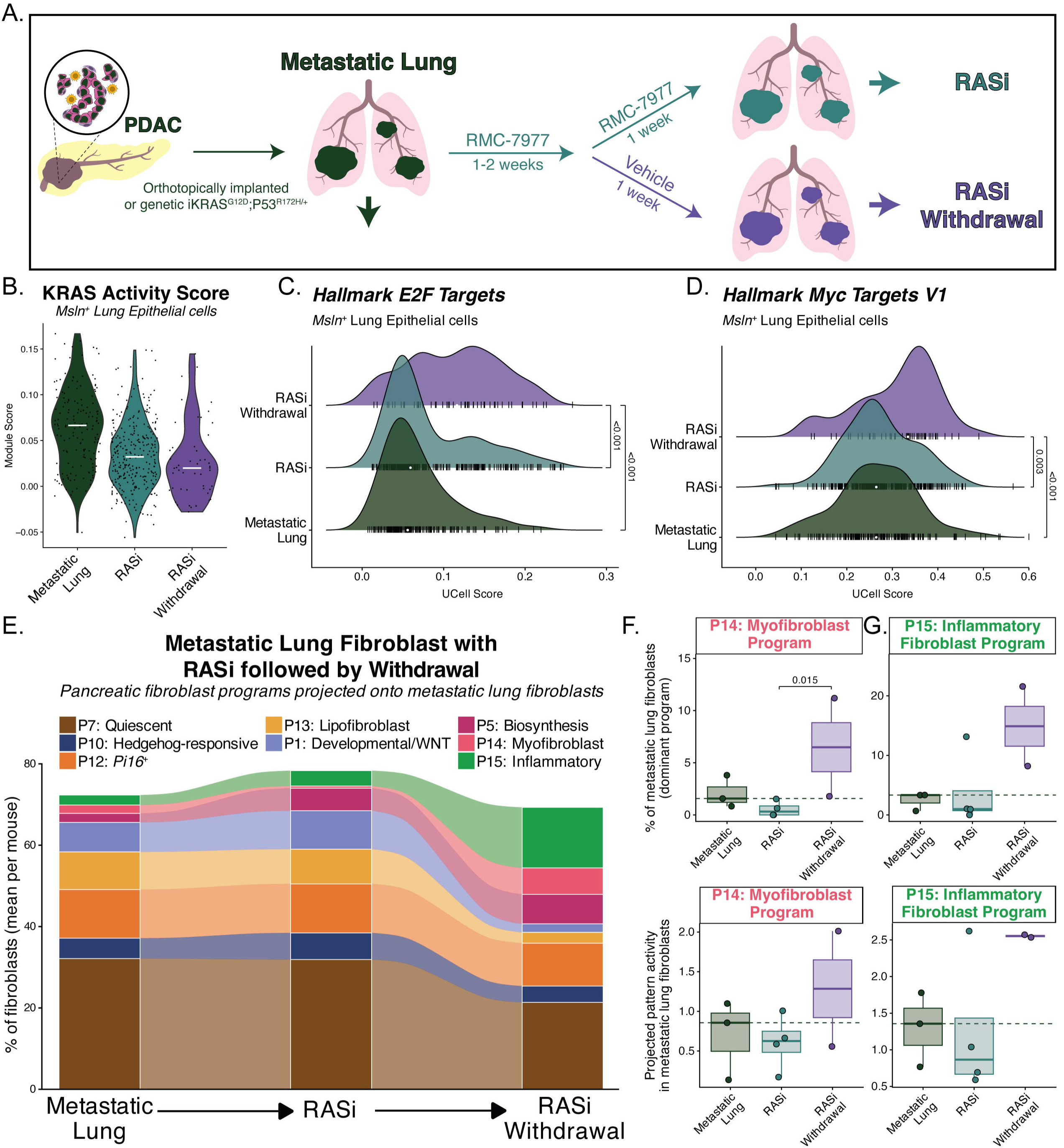
Withdrawal of RAS inhibition reactivates tumor cell growth programs and promotes fibroblast remodeling in metastatic lungs. A) Schematic of metastatic lung cohort. Mice bearing pancreatic cancer lung metastases were left untreated (“Metastatic Lung”), treated with RMC-7977 for 1 week (“RASi”), or treated with RMC-7977 for 1 week followed by one week of vehicle (“RASi Withdrawal”). Only lungs were profiled. B) Violin plot of KRAS activity within the Lung *Msln*^+^ epithelial cells as described in (Fig. 1F), grouped by experimental condition. C) Ridge plot of per-cell UCell scores for the Hallmark E2F Targets gene set in Lung *Msln*^+^ epithelial cells. White dots indicate experimental condition median. D) Ridge plot of per-cell UCell scores for the Hallmark Myc Targets V1 gene set in Lung *Msln*^+^ epithelial cells. White dots indicate experimental condition median. E) Dominant programs in metastatic lung fibroblasts, shown as the mean percentage of fibroblasts per mouse in each experimental group. Programs reaching 5% in at least one group are shown. F) Percentage of metastatic lung fibroblasts with the dominant program P14 (top) and mean projected P14 activity in fibroblasts (bottom), per mouse. Dashed line indicates Metastatic Lung median. Each point represents a sample. Groups were compared using binomial mixed models (abundance) or linear models on projected activity (activity), with RASi Withdrawal as the reference. Significant (Benjamini-Hochberg adjusted p-value < 0.05) pairwise comparisons are shown. G) Percentage of metastatic lung fibroblasts with the dominant program P15 (top) and mean projected P15 activity in fibroblasts (bottom), per mouse. Dashed line indicates Metastatic Lung median. Each point represents a sample. Groups were compared using binomial mixed models (abundance) or linear models on projected activity (activity), with RASi Withdrawal as the reference. No contrast reached significance.

To first identify metastatic tumor cells, we subset lung epithelial cells and identified a distinct *Msln*^+^*Sox9*^+^tdTomato^+^ cluster (hereafter referred to as *Msln*^+^) expressing high levels of *Kras* and *Trp53*, consistent with disseminated pancreatic tumor cells (**Supplemental Fig. 7A-B**). Additionally, we scored KRAS activity within lung epithelia as done with pancreatic epithelia in **Figure 1F**. We found that the *Msln*^+^ cluster showed the highest KRAS activity score, again consistent with disseminated pancreatic tumor cells (**Supplemental Fig. 7C**).

Examination of the KRAS activity score within *Msln*^+^ lung epithelial cells showed an expected decrease in KRAS activity in the RASi-treated group compared to the untreated Metastatic Lung. However, we did not see a rebound in KRAS activity within the RASi Withdrawal group (**Fig. 6B**). To get a better sense of what else might be happening in RASi Withdrawal tumor cells, we scored each cell for Hallmark gene signatures using UCell (**24**,**69**,**70**). Interestingly, we found the RASi Withdrawal condition was significantly enriched for the Hallmark DNA Repair, E2F Targets, and *Myc* Targets, indicative of reactivation of proliferation- and growth-associated transcriptional programs following treatment withdrawal and consistent with recent studies showing a role for MYC activation in acquired resistance to RASi (**88**,**89**).

Next, we sought to determine whether RASi withdrawal remodeled the metastatic microenvironment. To that end, we projected the pancreas-derived fibroblast programs onto fibroblasts from metastatic lung and assessed the dominant fibroblast programs after RAS inhibition and subsequent withdrawal of treatment (**Fig. 6E**). Similar to premetastatic lung, quiescent (P7) fibroblasts remained the dominant fibroblast population across all conditions; however, P7 did show a reduction in both abundance and activity with RASi withdrawal (**Supplemental Fig. 7E**). The biosynthesis (P5) program, which was associated with pharmacological RASi in both the pancreas and the premetastatic lung, remained at untreated levels in the RASi group, but expanded upon RASi withdrawal (**Supplemental Fig. 7F**).

In parallel, the fibroblast compartment underwent a marked shift toward activated states, with expansion of both the myofibroblast (P14) and inflammatory (P15) programs after RASi withdrawal. Quantification confirmed a significant increase in the abundance of P14-dominant fibroblasts, though activity only showed a nonsignificant upward trend (**Fig. 6F**). Likewise, the inflammatory (P15) fibroblast program exhibited a similar shift with increased abundance and activity upon RASi withdrawal (**Fig. 6G**). Together, these findings suggest that withdrawal of pharmacologic RAS inhibition remodels the metastatic fibroblast compartment toward inflammatory and myofibroblast states, coinciding with activation of proposed acquired resistance mechanisms.

## Discussion

Oncogenic KRAS mutations are a defining feature of pancreatic cancer, and with the recent FDA approval of the pan-RAS inhibitor daraxonrasib, understanding how RAS-targeted therapies remodel the tumor microenvironment is an increasingly important clinical question. Although genetically inducible and reversible KRAS mouse models have provided important insights into the consequences of KRAS inactivation (**3–6**,**90**,**91**), our study demonstrates that pharmacologic RAS inhibition does not phenocopy KRAS inactivation. While both interventions suppress KRAS activation and promote expansion of interferon-activated *Ccr2*^+^ macrophages, they diverge in their effects on fibroblasts. Genetic KRAS inactivation promoted expansion of a quiescent fibroblast state associated with loss of fibroblast-activating signals, whereas pharmacologic RAS inhibition preserved biosynthesis and activated fibroblast programs while restoring homeostatic signaling pathways. Notably, RAS-inhibited fibroblasts also selectively lost lymphocyte-derived signals, including CD4 T cell-derived IFNγ and CD8 T cell-derived TNFα. These observations may have important implications for ongoing efforts to combine RAS inhibitors with immunotherapies, especially given recent preclinical studies demonstrating combination immunotherapy is required for the most durable responses to RAS inhibition (**84–86**). Collectively, these findings indicate that systemic RAS inhibition remodels the pancreatic microenvironment through mechanisms that are distinct from those of epithelial-specific KRAS inactivation and illustrate previously unappreciated direct and indirect effects of pan-RAS inhibition on stromal and immune cell populations.

Beyond the primary tumor, we found many of the pancreas-derived myeloid and fibroblast programs were shared across distant organs. Of particular interest was the biosynthesis fibroblast program which, similar to pancreas, showed increased abundance and activity in RAS inhibitor-treated lung fibroblasts. These findings raise the possibility that RAS inhibitors directly promote a metabolically active fibroblast state in multiple tissues. Whether this program reflects a beneficial stromal response to systemic RAS inhibition or instead contributes to disease recurrence and therapeutic resistance remains an important unanswered question. Consistent with the idea of dynamic fibroblast evolution during therapy, we also demonstrated that withdrawal of RAS inhibition in metastatic lungs was accompanied by expansion of myofibroblast and inflammatory fibroblast programs. Moreover, metastatic tumor cells showed activation of MYC and E2F signaling despite persistent suppression of KRAS activity following RAS inhibitor withdrawal, suggesting activation of early resistance-associated gene signatures and consistent with recent studies implicating MYC signaling in acquired resistance to RAS-targeted therapies (**88**,**89**). Together, these findings suggest that stromal remodeling induced by RAS inhibition persists throughout metastatic disease and continues to evolve during therapeutic withdrawal, potentially regulating subsequent disease progression.

A major limitation of this study is the fact that all findings are based on murine models, leaving several key questions unanswered. Most notably, it remains unclear whether fibroblast and myeloid states identified here are similarly present in human disease, whether pharmacologic RAS inhibition induces comparable microenvironment remodeling in patients, and whether the withdrawal-associated programs truly mirror and contribute to therapeutic resistance. Currently, publicly available datasets from patients treated with pan-RAS inhibitors are not yet available. As these datasets emerge, it will be extremely important to validate whether the distinct fibroblast states, systemic stromal responses, and withdrawal-associated remodeling we’ve identified translate to human pancreatic cancer. Furthermore, our analyses relied on single cell RNA sequencing and computational inference of cell-cell communication; complementary spatial approaches will be necessary to confirm the physical orientation of these cellular states and the signaling interactions proposed to underlie their evolution. Lastly, comparisons of KRAS-OFF and RASi should be interpreted with the recognition that genetic KRAS inactivation is restricted to pancreatic epithelium, whereas pharmacologic RAS inhibition acts systemically, making it difficult to fully separate the consequences of epithelial KRAS suppression from direct effects on stromal and immune cell populations.

Together with our previously published work (**92**), this study establishes a comprehensive single cell resource investigating tissue niche dynamics throughout pancreatic cancer progression. By integrating healthy pancreas, premalignant PanIN, and established PDAC with genetic KRAS inactivation and pharmacologic RAS inhibition, our resource enables comparisons of epithelial, immune, and stromal populations across disease stage and therapeutic intervention. Importantly, the inclusion of matched lung and liver samples extends these analyses beyond the pancreas, providing the opportunity to investigate how local and distant tissue niches evolve in parallel. These datasets provide a foundation for identifying additional cell states, investigating intercellular signaling, and examining the conservation of transcriptional programs across organs and stages of disease. We anticipate this resource will support future studies of pancreatic cancer progression, metastatic niche formation, and responses to RAS-targeted therapies.

Overall, these findings establish that pharmacologic RAS inhibition reshapes the pancreatic microenvironment through mechanisms distinct from genetic KRAS inactivation. Beyond inducing unique fibroblast program states within the pancreas, RAS inhibition promotes systemic stromal remodeling that extends to distant organs and persists during metastatic disease. Finally, withdrawal of therapy reveals coordinated reactivation of tumor cell growth signatures and fibroblast remodeling in metastatic pancreatic cancer, identifying candidate microenvironmental processes that may contribute to therapeutic resistance and disease recurrence.

## Data Availability

Previously published datasets are listed in **Supplemental Table 5**. The scRNA-seq datasets generated in this study will be made publicly available upon publication. Complete R scripts used for processing, analyzing, and visualizing datasets will be made publicly available upon publication. Processed data used to generate figures will be made publicly available upon publication. All other raw data generated in this study are available upon request from the corresponding author.

## Authors’ Contributions

**E.L. Lasse Opsahl:** Conceptualization, data curation, software, formal analysis, funding acquisition, validation, investigation, visualization, methodology, project administration, writing. **C.E. Espinoza:** Investigation, methodology. **J.O. Okoye:** Validation, investigation. **T. Giridharan:** Methodology, formal analysis. **R.J. Kumar:** Investigation. **J. Wang:** Investigation. **E. Shugars:** Validation, investigation. **Y. Zhang:** Validation, investigation. **T.L. Frankel:** Resources. **E.J. Fertig:** Conceptualization, resources, data curation, software, supervision, funding acquisition, visualization, methodology, project administration, writing. **M. Pasca di Magliano:** Conceptualization, resources, data curation, supervision, funding acquisition, visualization, project administration, writing.

## Acknowledgments

The authors thank Lee Olsen for her editing services and Christopher Strayhorn for providing histopathology support. We thank all members of the Pasca di Magliano and Fertig Labs and the Pancreatic Disease Initiative for their feedback. Claude (Claude Opus 5.5 Anthropic) was used to assist with generating and debugging R code for data analysis; all code was reviewed, tested, and validated by the authors. This work was conducted within the Rogel and Blondy Center for Pancreatic Cancer at the Rogel Cancer Center, University of Michigan. We acknowledge technical support from the University of Michigan Advanced Genomics Core, the University of Michigan Unit for Laboratory Animal Medicine Pathology Core Facility, and the Rogel Cancer Center Tissue and Molecular Pathology Shared Resource. This research was supported by the University of Michigan Advanced Genomics Core, the Single Cell Spatial Analysis Program, and NIH/NCI under award number P30CA046592 by the use of the following Cancer Center Shared Resource: Single Cell and Spatial Analysis Shared Resource. E.L. Lasse Opsahl was funded by the NIH/NCI Cancer Biology Training Program T32CA009676 at the University of Michigan, the Rogel Cancer Center Training, Education, and Career Development Graduate Student Scholarship, and the NIH/NCI Cancer Biology Training Program T32CA154274 at the University of Maryland, Baltimore. R.J. Kumar was funded by the NIH NRSA F32 Award F32CA301657 and the Department of Surgery, Michigan Medicine, University of Michigan. Work in the M. Pasca di Magliano Laboratory was supported by NIH/NCI grants R01CA271510 and R01CA275182. M. Pasca di Magliano and T.L. Frankel were supported by NIH/NCI R01CA268426. T.L. Frankel was also supported by VA BLR&D Merit Award 5I01BX005777, NIH/NIDDK 5R01DK128102, and NIH/NCI U01CA274154. M. Pasca di Magliano and E.J. Fertig were supported by U54CA274371.

