## Supplemental Table 5 for "Tissue Niches Adapt Throughout PDAC Carcinogenesis and Undergo Systemic Remodeling following Genetic KRAS Inactivation and Pharmacologic RAS inhibition"

***Supplemental Table 5: Sequencing datasets.***

| Model | Original Publication | NCBI Accession Number |
| --- | --- | --- |
| Healthy murine pancreata (Healthy 1-5) | EL Lasse Opsahl *et al* 2026 | GEO# GSE292712<br>GSM9123775, GSM9123776, GSM9123777, GSM9162119, GSM9162120 |
| iKRAS 16 weeks ON pancreata (PanIN 1-3) | EL Lasse Opsahl *et al* 2026 | GEO# GSE292712<br>GSM9123784, GSM9123785, GSM9123786 |
| iKRAS 16 weeks ON + 1 week OFF pancreata (OFF 1-2) | EL Lasse Opsahl *et al* 2026 | GEO# GSE292712<br>GSM9123782, GSM9123783 |
| Healthy murine lung (Healthy 1-7) | EL Lasse Opsahl *et al* 2026 | GEO# GSE292712<br>GSM8864044, GSM8864046, GSM8864048, GSM9123779, GSM9123778, GSM8864052, GSM8864056 |
| iKRAS 16 weeks ON lung (EL-PMN 1-3) | EL Lasse Opsahl *et al* 2026 | GEO# GSE292712<br>GSM8864043, GSM8864045, GSM8864047 |
| iKRAS 16 weeks ON + 1 week OFF lung (OFF 1-2) | EL Lasse Opsahl *et al* 2026 | GEO# GSE292712<br>GSM9123780, GSM9123781 |
