## Supplemental Figures for "Tissue Niches Adapt Throughout PDAC Carcinogenesis and Undergo Systemic Remodeling following Genetic KRAS Inactivation and Pharmacologic RAS inhibition"

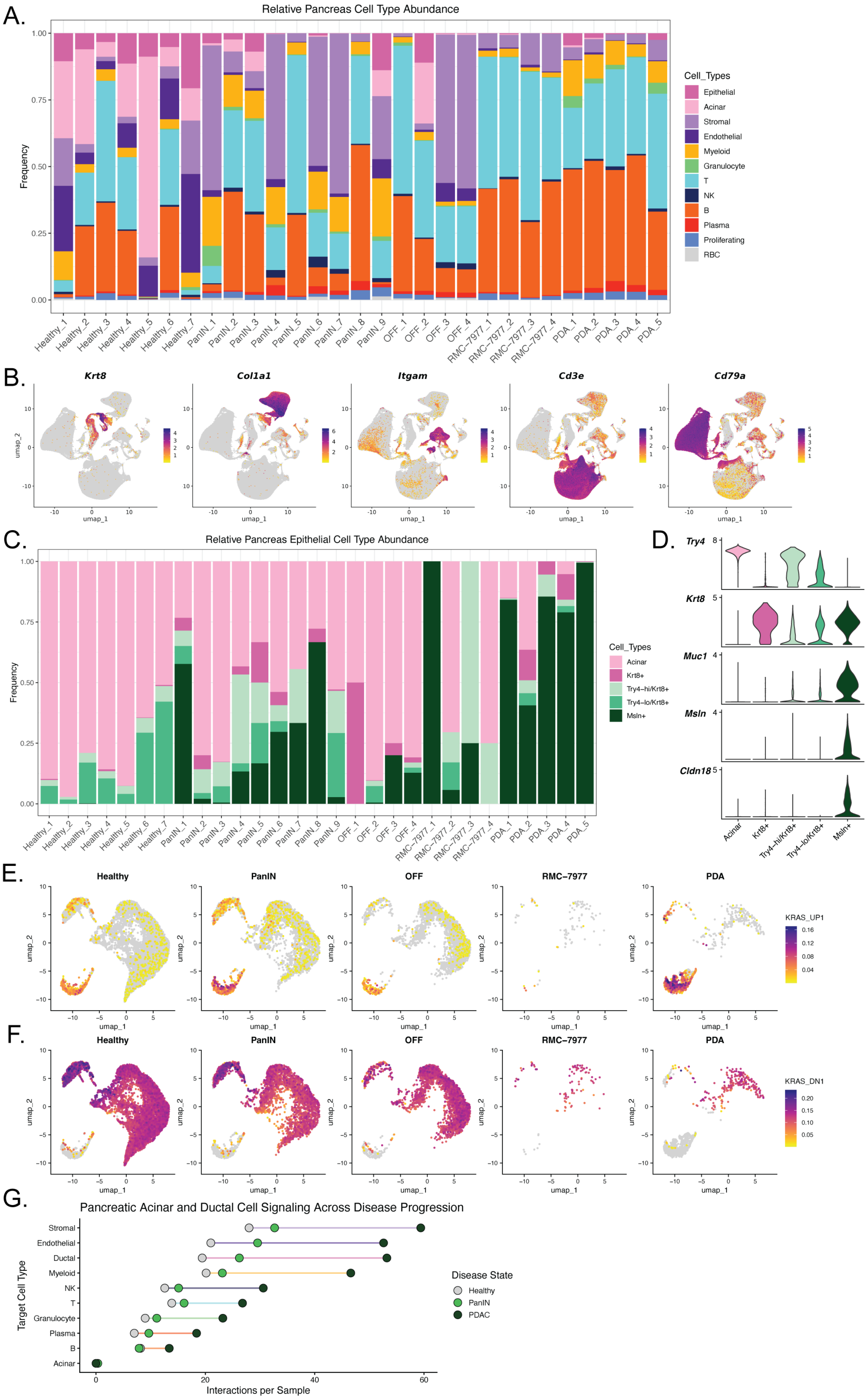

A.
Relative Pancreas Cell Type Abundance
Frequency
1.00
0.75
0.50
0.25
0.00
Healthy_1
Healthy_2
Healthy_3
Healthy_4
Healthy_5
Healthy_6
Healthy_7
PanIN_1
PanIN_2
PanIN_3
PanIN_4
PanIN_5
PanIN_6
PanIN_7
PanIN_8
PanIN_9
OFF_1
OFF_2
OFF_3
OFF_4
RMC−7977_1
RMC−7977_2
RMC−7977_3
RMC−7977_4
PDA_1
PDA_2
PDA_3
PDA_4
PDA_5
Cell_Types
Epithelial
Acinar
Stromal
Endothelial
Myeloid
Granulocyte
T
NK
B
Plasma
Proliferating
RBC
B.
Krt8
Col1a1
Itgam
Cd3e
Cd79a
umap_2
umap_1
C.
Relative Pancreas Epithelial Cell Type Abundance
Frequency
1.00
0.75
0.50
0.25
0.00
Healthy_1
Healthy_2
Healthy_3
Healthy_4
Healthy_5
Healthy_6
Healthy_7
PanIN_1
PanIN_2
PanIN_3
PanIN_4
PanIN_5
PanIN_6
PanIN_7
PanIN_8
PanIN_9
OFF_1
OFF_2
OFF_3
OFF_4
RMC−7977_1
RMC−7977_2
RMC−7977_3
RMC−7977_4
PDA_1
PDA_2
PDA_3
PDA_4
PDA_5
Cell_Types
Acinar
Krt8+
Try4−hi/Krt8+
Try4−lo/Krt8+
Msln+
D.
Try4 8
Krt8 5
Muc1 4
Msln 4
Cldn18 5
Acinar
Krt8+
Try4−hi/Krt8+
Try4−lo/Krt8+
Msln+
E.
Healthy
PanIN
OFF
RMC−7977
PDA
umap_2
umap_1
10
5
0
−5
−10
−10 −5 0 5
KRAS_UP1
0.16
0.12
0.08
0.04
F.
Healthy
PanIN
OFF
RMC−7977
PDA
umap_2
umap_1
10
5
0
−5
−10
−10 −5 0 5
KRAS_DN1
0.20
0.15
0.10
0.05
G.
Pancreatic Acinar and Ductal Cell Signaling Across Disease Progression
Target Cell Type
Stromal
Endothelial
Ductal
Myeloid
NK
T
Granulocyte
Plasma
B
Acinar
0 20 40 60
Interactions per Sample
Disease State
Healthy
PanIN
PDAC

*Supplemental Figure 1:*

A) Relative abundance bar plot of broad pancreatic cell types grouped by sample.

B) Feature plots of marker genes (*Krt8*, *Col1a1*, *Itgam*, *Cd3e*, and *Cd79a*) used to name clusters.

C) Relative abundance bar plot of epithelial cell subtypes grouped by sample.

D) Stacked violin plot of markers used to label epithelial cell subtypes.

E) Feature plot of the Hallmark_KRAS_Signaling_Up module score grouped by experimental condition.

F) Feature plot of the Hallmark_KRAS_Signaling_Down module score grouped by experimental condition.

G) Plot showing the average number of predicted ligand-receptor interactions per sample sent by acinar and ductal cells to each target cell type in healthy pancreas, PanIN, and PDAC. Points show the mean number of interactions per sample for each disease state. Interactions were inferred using dominoSignal.

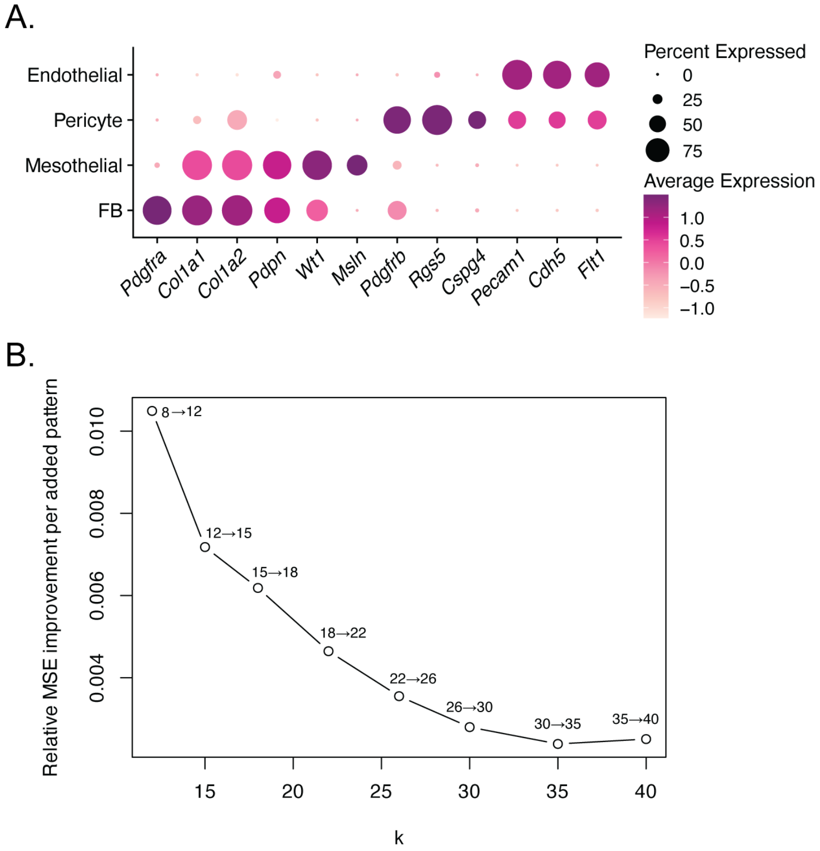


*Supplemental Figure 2:*

A) Dot plot of marker genes used to label stromal cell clusters.

B) Rank survey using non-negative matrix factorization (NNLM) to determine the number of patterns ($k$) for the stromal cell CoGAPS run. Each point shows the relative improvement in mean squared reconstruction error per added pattern for the labelled step, plotted at the large k.

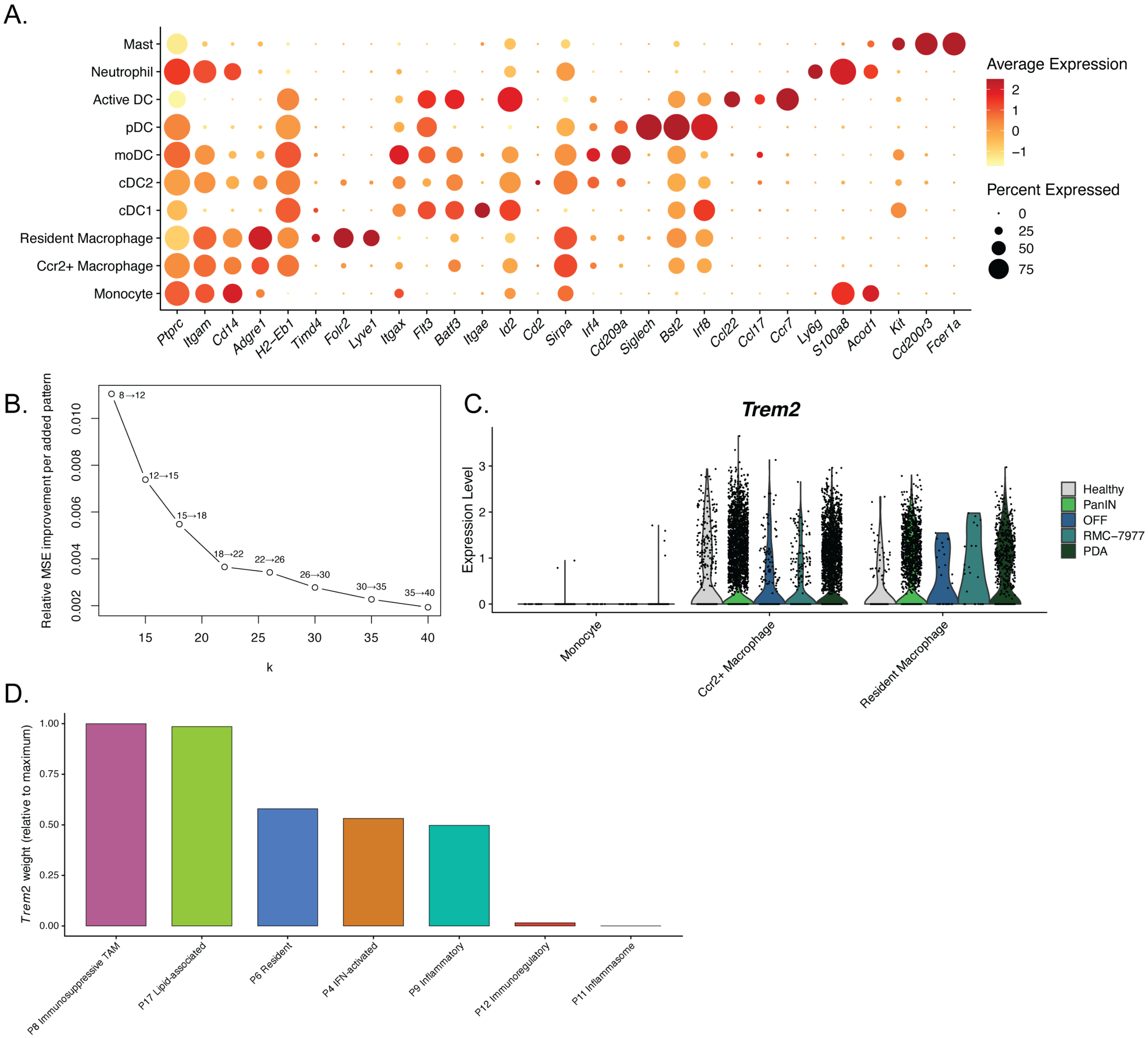


*Supplemental Figure 3:*

A) Dot plot of marker genes used to label myeloid cell clusters.

B) Rank survey using non-negative matrix factorization (NNLM) to determine the number of patterns (*k*) for the myeloid cell CoGAPS run. Each point shows the relative improvement in mean squared reconstruction error per added pattern for the labelled step, plotted at the large k.

C) Violin plot of *Trem2* expression in monocytes, Ccr2+ macrophages, and resident macrophages, split by experimental condition.

D) Bar plot showing the relative weight of *Trem2* to each of the macrophage/monocyte CoGAPS patterns according to the feature loadings.

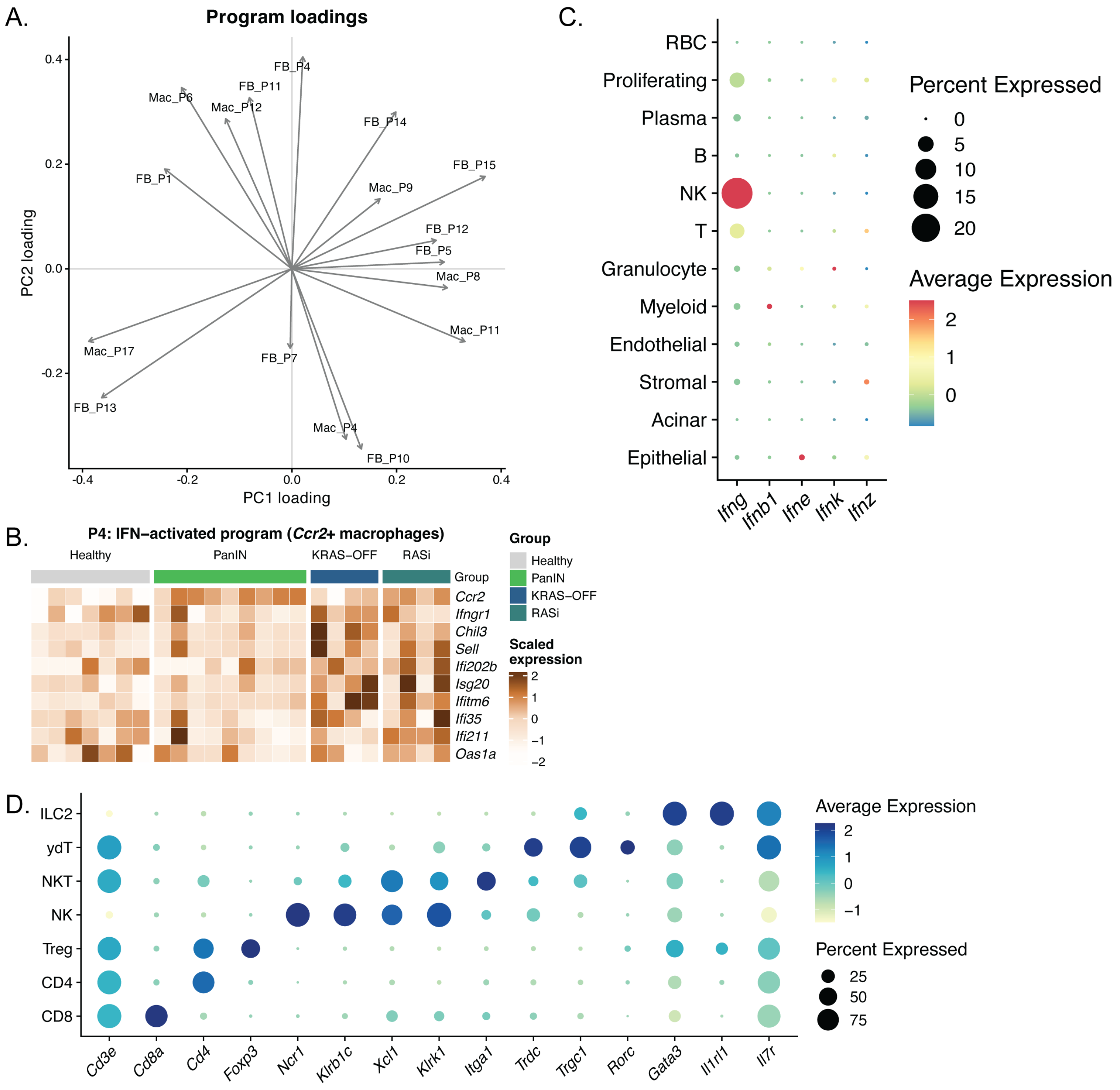



*Supplemental Figure 4:*

A) Program loadings from principal component analysis (PCA) of per-mouse activity of fibroblast and monocyte/macrophage programs, fit on Healthy, PanIN, and PDAC samples, with KRAS-OFF and RASi samples projected onto the same axes.

B) Heatmap of mean expression of P4: IFN-activated Macrophage Program pattern marker genes within $Ccr2^+$ macrophages, scaled across mice for each gene. Columns are individual samples grouped by condition.

C) Dot plot of interferon gene (*Ifng*, *Ifnb1,* *Ifne*, *Ifnk*, and *Ifnz*) expression within all pancreas broad cell types.

D) Dot plot of marker genes used to label T and NK cell clusters.

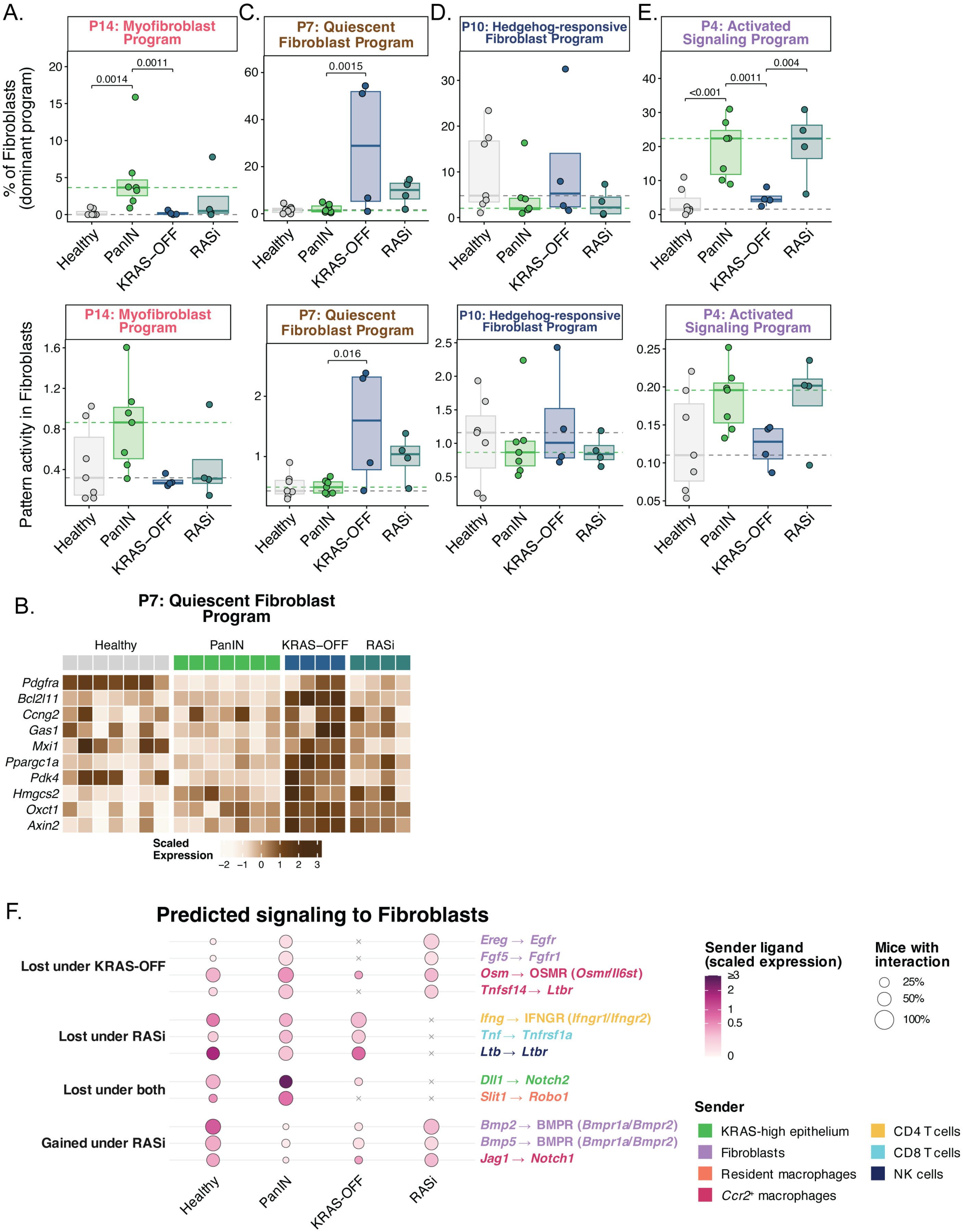


*Supplemental Figure 5:*

A) Percentage of fibroblasts with the dominant program P14 (top) and mean activity of P14 in fibroblasts (bottom), per mouse. Dashed lines indicate Healthy and PanIN medians. Each point represents a sample. Groups were compared using binomial mixed models (abundance) or linear models on log1p-transformed activity (activity), with PanIN as the reference. Significant (Benjamini-Hochberg adjusted p-value $< 0.05$) pairwise comparisons are shown.

B) Heatmap of mean expression of P7: Quiescent Fibroblast Program pattern marker genes within $\textit{Ccr2}^{+}$ macrophages, scaled across mice for each gene. Columns are individual samples grouped by condition.

C) Percentage of fibroblasts with the dominant program P7 (top) and mean activity of P7 in fibroblasts (bottom), per mouse. Dashed lines indicate Healthy and PanIN medians. Each point represents a sample. Groups were compared using binomial mixed models (abundance) or linear models on log1p-transformed activity (activity), with PanIN as the reference. Significant (Benjamini-Hochberg adjusted p-value $< 0.05$) pairwise comparisons are shown.

D) Percentage of fibroblasts with the dominant program P10 (top) and mean activity of P10 in fibroblasts (bottom), per mouse. Dashed lines indicate Healthy and PanIN medians. Each point represents a sample. Groups were compared using binomial mixed models (abundance) or linear models on log1p-transformed activity (activity), with PanIN as the reference. No contrast reached significance.

E) Percentage of fibroblasts with the dominant program P4 (top) and mean activity of P4 in fibroblasts (bottom), per mouse. Dashed lines indicate Healthy and PanIN medians. Each point represents a sample. Groups were compared using binomial mixed models (abundance) or linear models on log1p-transformed activity (activity), with PanIN as the reference. Significant (Benjamini-Hochberg adjusted p-value $< 0.05$) pairwise comparisons are shown.

F) Predicted ligand-receptor interactions targeting fibroblasts, grouped by whether they were lost under KRAS-OFF, lost under RASi, Lost under both, or gained under RASi relative to PanIN. Dot size indicates the percentage of samples in which the interaction was predicted. Color indicates the mean scaled expression of the ligand in the sender population. x indicates interactions not predicted in any mouse of that group. Ligand-receptor labels are colored by sender cell type. Receptor complexes are shown with their subunit genes.

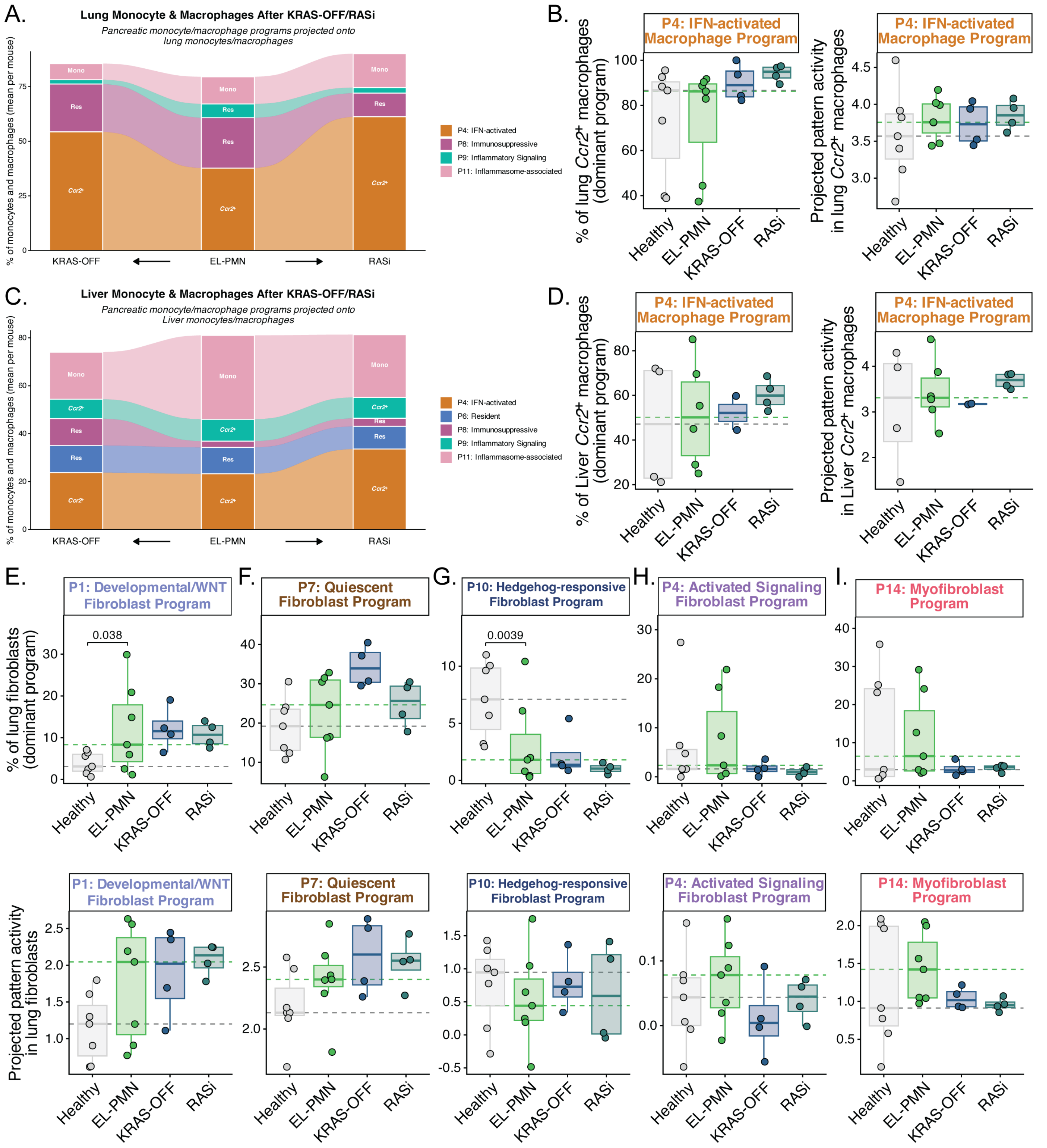


*Supplemental Figure 6:*

A) Dominant monocyte and macrophage programs projected onto lung monocytes and macrophages after KRAS-OFF and RASi, shown as the mean percentage of lung monocytes and macrophages per mouse in each group. Programs reaching at least 10% of their own cell type and 5% of all monocytes and macrophages in at least one group are shown. Blocks are labeled by cell type (Mono = monocytes; $Ccr2^+$ = $Ccr2^+$ macrophages; Res = resident macrophages).

B) Percentage of lung $Ccr2^+$ macrophages with the dominant program P4 (left) and mean P4 activity in lung $Ccr2^+$ macrophages (right), per mouse. Dashed lines indicate Healthy and EL-PMN medians. Each point represents a sample. Groups were compared using binomial mixed models (abundance) or linear models on log1p-transformed activity (activity), with EL-PMN as the reference. No contrast reached significance.

C) Dominant monocyte and macrophage programs projected onto liver monocytes and macrophages after KRAS-OFF and RASi, shown as the mean percentage of liver monocytes and macrophages per mouse in each group. Programs reaching at least 10% of their own cell type and 5% of all monocytes and macrophages in at least one group are shown. Blocks are labeled by cell type (Mono = monocytes; $Ccr2^+$ = $Ccr2^+$ macrophages; Res = resident macrophages).

D) Percentage of liver $Ccr2^+$ macrophages with the dominant program P4 (left) and mean P4 activity in liver $Ccr2^+$ macrophages (right), per mouse. Dashed lines indicate Healthy and EL-PMN medians. Each point represents a sample. Groups were compared using binomial mixed models (abundance) or linear models on log1p-transformed activity (activity), with EL-PMN as the reference. No contrast reached significance.

E) Percentage of lung fibroblasts with the dominant program P1 (top) and mean activity of P1 in lung fibroblasts (bottom), per mouse. Dashed lines indicate Healthy and EL-PMN medians. Each point represents a sample. Groups were compared using binomial mixed models (abundance) or linear models on log1p-transformed activity (activity), with EL-PMN as the reference. Significant (Benjamini-Hochberg adjusted p-value $< 0.05$) pairwise comparisons are shown.

F) Percentage of lung fibroblasts with the dominant program P7 (top) and mean activity of P7 in lung fibroblasts (bottom), per mouse. Dashed lines indicate Healthy and EL-PMN medians. Each point represents a sample. Groups were compared using binomial mixed models (abundance) or linear models on log1p-transformed activity (activity), with EL-PMN as the reference. No contrast reached significance.

G) Percentage of lung fibroblasts with the dominant program P10 (top) and mean activity of P10 in lung fibroblasts (bottom), per mouse. Dashed lines indicate Healthy and EL-PMN medians. Each point represents a sample. Groups were compared using binomial mixed models (abundance) or linear models on log1p-transformed activity (activity), with EL-PMN as the reference. Significant (Benjamini-Hochberg adjusted p-value $< 0.05$) pairwise comparisons are shown.

H) Percentage of lung fibroblasts with the dominant program P4 (top) and mean activity of P4 in lung fibroblasts (bottom), per mouse. Dashed lines indicate Healthy and EL-PMN medians. Each point represents a sample. Groups were compared using binomial mixed models (abundance) or linear models on log1p-transformed activity (activity), with EL-PMN as the reference. No contrast reached significance.

I) Percentage of lung fibroblasts with the dominant program P14 (top) and mean activity of P14 in lung fibroblasts (bottom), per mouse. Dashed lines indicate Healthy and EL-PMN medians. Each point represents a sample. Groups were compared using binomial mixed models (abundance) or linear models on log1p-transformed activity (activity), with EL-PMN as the reference. No contrast reached significance.

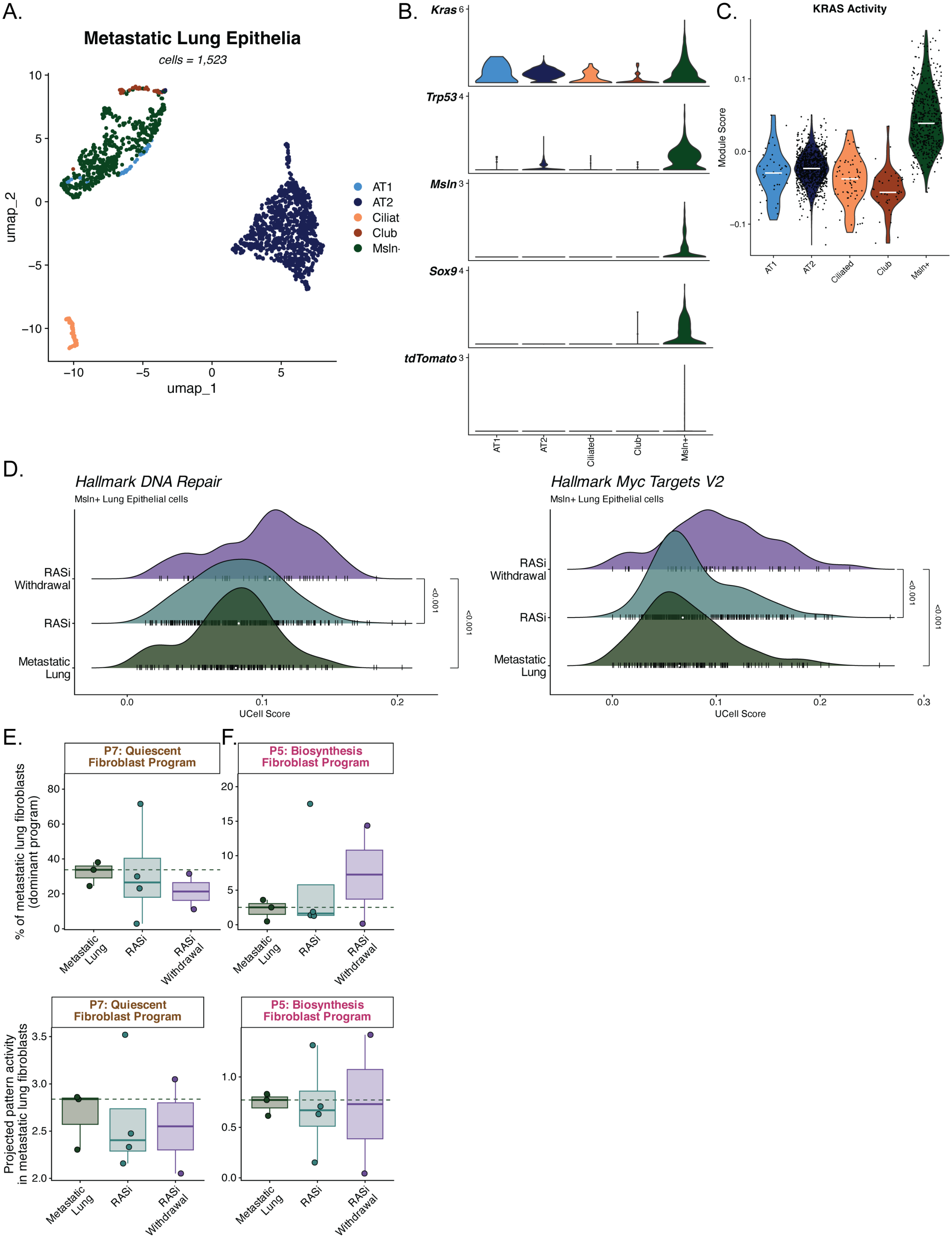

A.
Metastatic Lung Epithelia
cells = 1,523
umap_2
10
5
0
−5
−10
−10
−5
0
5
umap_1
AT1
AT2
Ciliat
Club
Msln·
B.
Kras
6
Trp53
4
Msln
3
Sox9
4
tdTomato
3
AT1
AT2
Ciliated
Club
Msln+
C.
KRAS Activity
Module Score
0.1
0.0
−0.1
AT1
AT2
Ciliated
Club
Msln+
D.
Hallmark DNA Repair
Msln+ Lung Epithelial cells
RASi Withdrawal
RASi
Metastatic Lung
<0.001
<0.001
0.0
0.1
0.2
UCell Score
Hallmark Myc Targets V2
Msln+ Lung Epithelial cells
RASi Withdrawal
RASi
Metastatic Lung
<0.001
<0.001
0.0
0.1
0.2
0.3
UCell Score
E.
P7: Quiescent Fibroblast Program
% of metastatic lung fibroblasts (dominant program)
80
60
40
20
0
Metastatic Lung
RASi
RASi Withdrawal
P7: Quiescent Fibroblast Program
Projected pattern activity in metastatic lung fibroblasts
3.5
3.0
2.5
2.0
Metastatic Lung
RASi
RASi Withdrawal
F.
P5: Biosynthesis Fibroblast Program
20
15
10
5
0
Metastatic Lung
RASi
RASi Withdrawal
P5: Biosynthesis Fibroblast Program
1.0
0.5
0.0
Metastatic Lung
RASi
RASi Withdrawal

*Supplemental Figure 7:*

A) UMAP of subclustered metastatic lung epithelial cells (cells = 1,523) grouped by epithelial cell subtype.

B) Stacked violin plot of markers used to label lung epithelial cell subtypes.

C) Violin plot of KRAS activity grouped by epithelial cell subtype.

D) Ridge plots of per-cell UCell scores for the Hallmark DNA Repair and Myc Targets V2 gene sets in *Msln*$^+$ lung epithelial cells grouped by experimental condition. White dots indicate experimental condition median.

E) Percentage of metastatic lung fibroblasts with the dominant program P7 (top) and mean projected P7 activity in fibroblasts (bottom), per mouse. Dashed line indicates Metastatic Lung median. Each point represents a sample. Groups were compared using binomial mixed models (abundance) or linear models on projected activity (activity), with RASi Withdrawal as the reference. No contrast reached significance.

F) Percentage of metastatic lung fibroblasts with the dominant program P5 (top) and mean projected P5 activity in fibroblasts (bottom), per mouse. Dashed line indicates Metastatic Lung median. Each point represents a sample. Groups were compared using binomial mixed models (abundance) or linear models on projected activity (activity), with RASi Withdrawal as the reference. No contrast reached significance.
